# Deep source imaging with OP-MEG: leveraging flexible sensor placement and advanced forward models

**DOI:** 10.64898/2026.12.09.772511

**Authors:** Sascha P. Woelk, Johannes Vorwerk, Sajjad Zabbah, Ken-Ichiro Tsutsui, Keiichi Kitajo, Gareth R. Barnes, Sven Bestmann

**Author notes:** Corresponding author: Sascha P. Woelk, Department of Clinical and Movement Neurosciences, UCL Queen Square Institute of Neurology Queen Square, London WC1N 3BG, United Kingdom.

## Abstract

Free from the requirement for cryogenic cooling, OP-MEG permits sensor placement beyond the rigid, scalp-only arrangements of conventional MEG. This flexibility opens new opportunities for the development of anatomically-informed sensor layouts, optimised for brain areas that are challenging to image, but may also place greater demands on the anatomical accuracy of the forward model.

In this simulation study, we compared a conventional scalp-only OP-MEG sensor array to an extended whole-head array additionally covering the face and neck, in both single-axis and triaxial configurations. To evaluate the importance of anatomical accuracy of the forward model, we benchmarked the Nolte Corrected Sphere (NCS) and three-compartment Boundary Element Method (BEM) against a six-compartment Finite Element Method (FEM) reference solution.

The whole-head array improved signal-to-noise ratio (SNR) for 25.6% of cortical sources, 36.6% of subcortical sources, and 15.6% of cerebellar sources, with the greatest benefits observed for the lateral and medial orbitofrontal, parahippocampal and entorhinal cortices, and rostral anterior cingulate, alongside more modest but widespread improvements for the subcortex. Total information capacity increased by 11–18%, with the largest relative gain for the subcortex. Compared to the FEM reference solution, the BEM more closely reproduced field topographies than the NCS, particularly for deeper sources, while both simplified models overestimated cortical and underestimated subcortical and cerebellar source amplitudes. Triaxial OP-MEG sensors increased signal strength for all source spaces, while yielding a 22-33% gain in total information capacity over single-axis sensors.

Together, these findings demonstrate the potential of extended OP-MEG arrays to improve imaging of otherwise difficult-to-image brain regions, particularly when combined with anatomically accurate forward modelling.

## **1.** Introduction

### 1.1. The opportunity of optically-pumped magnetoencephalography

Optically-pumped magnetoencephalography (OP-MEG) is a new generation of wearable neuroimaging, which – unlike conventional magnetoencephalography (MEG) systems – does not require cryogenic cooling (Boto et al., 2018, 2021; Seymour et al., 2021; Tierney et al., 2019). This offers unique flexibility for sensor placement and optimised, anatomically informed sensor layouts (Hill et al., 2020). Customized sensor layouts can yield meaningful increases in signal strength and improve source separability, thereby enhancing sensitivity to deeper sources, including in subcortical and cerebellar areas (Barry et al., 2019; Matsubara et al., 2026; Roos et al., 2026; Tierney et al., 2021). In principle, sensors can be placed around the entire head, including the forehead, temples, neck, or jaws. Such sensor placement might be beneficial for detecting signals from brain areas that are challenging to image with conventional E/MEG coverage, such as orbitofrontal and medial temporal regions.

In addition, whereas conventional MEG sensors typically measure the biomagnetic field along a single (radial) axis, OP-MEG sensors are available in dual-axis and triaxial configurations (Boto et al., 2022; Brookes et al., 2021) that can measure the field along multiple orthogonal directions. Triaxial OP-MEG sensors can thus fully characterise the magnetic field vector at each sensor location, thereby yielding higher signal strength and improved interference suppression (Brookes et al., 2021; Nurminen et al., 2013; Rea et al., 2022). This is particularly relevant for the measurement of sources deeper in the brain (Ahlfors et al., 2010; Piastra et al., 2021).

### 1.2. Combining optimised sensor arrays, head models, and forward solutions

To correctly identify active brain areas, accurate simulation of the magnetic field generated by neural activity is crucial. This in turn relies on a realistic head model and solution of the forward problem, through numerical methods that are able to describe the distribution of volume currents in varying tissue types and geometries that contribute to the measured magnetic fields (Hämäläinen et al., 1993). The most realistic head model routinely used in MEG studies is a three-compartment model for which the head is discretised using the scalp, outer skull, and inner skull surfaces, and the forward problem is usually solved using the Boundary Element Method (BEM), which employs boundary integral equations (Hämäläinen & Sarvas, 1989; Stenroos et al., 2014). The BEM offers computational efficiency and easy implementation via various neuroimaging toolboxes. However, drawbacks of the BEM include that tissue conductivity anisotropy cannot be considered, and that most BEM implementations are limited to nested, non-intersecting compartments.

Moreover, its computational efficiency relies on representing tissue boundaries with relatively smooth, simplified surfaces. Accurate representation of features such as the intricate folding of the cerebral and cerebellar cortices and the complex anatomy of the facial region, would significantly increase computational complexity because of the high mesh resolution needed to represent their shape correctly, and thereby diminish this advantage (Stenroos et al., 2014; Vorwerk et al., 2012).

An alternative, although more computationally demanding, approach is utilisation of the Finite Element Method (FEM), which relies on discretisation of the head into small volumetric elements, allowing for approximation of tissue geometries and conductivities in more detail (Haueisen, Ramon, et al., 1997; Vorwerk et al., 2012). The FEM has, for example, been employed to model the layered structure of the human skull including both spongy and compact bone (Dannhauer et al., 2011), white matter anisotropy (Vorwerk et al., 2014), and the complex structures around the human spinal cord (O’Neill et al., 2025). User-friendly implementations of the FEM are now available in an increasing number of toolboxes, including FieldTrip (Vorwerk et al., 2018) and Brainstorm (Medani et al., 2023).

### 1.3. The present study

This simulation study investigates how an extended sensor layout and the choice of forward model influence source detectability with OP-MEG if one were to break free from the conventional scalp-only helmet design. We hypothesized that additional sensors placed over the face and neck may enhance detection of sources in orbitofrontal, inferior temporal, and cerebellar regions, as well as in deep brain structures. We also hypothesized that extended sensor layouts may benefit from more anatomically realistic forward models. We expected forward model complexity to be particularly important for obtaining accurate predictions of the magnetic fields generated by sources deep in the brain and those located near anatomical structures such as the nasal cavities and the eyeballs, which may contribute to complex field propagation patterns. Finally, building on previous studies demonstrating the benefits of triaxial OP-MEG sensors (Boto et al., 2022; Brookes et al., 2021; Roos et al., 2026), we assessed whether a triaxial configuration improves source detectability in a whole-head array, relative to traditional single-axis sensors.

## 2. Methods

### 2.1. Sensor array configurations

We simulated two sensor arrays: a typical scalp-only OP-MEG sensor array, and an extended whole-head sensor array additionally covering the face and the lower areas on the sides of the head and down the neck (see Figure 1 for an illustration of the design).

**Figure 1.**
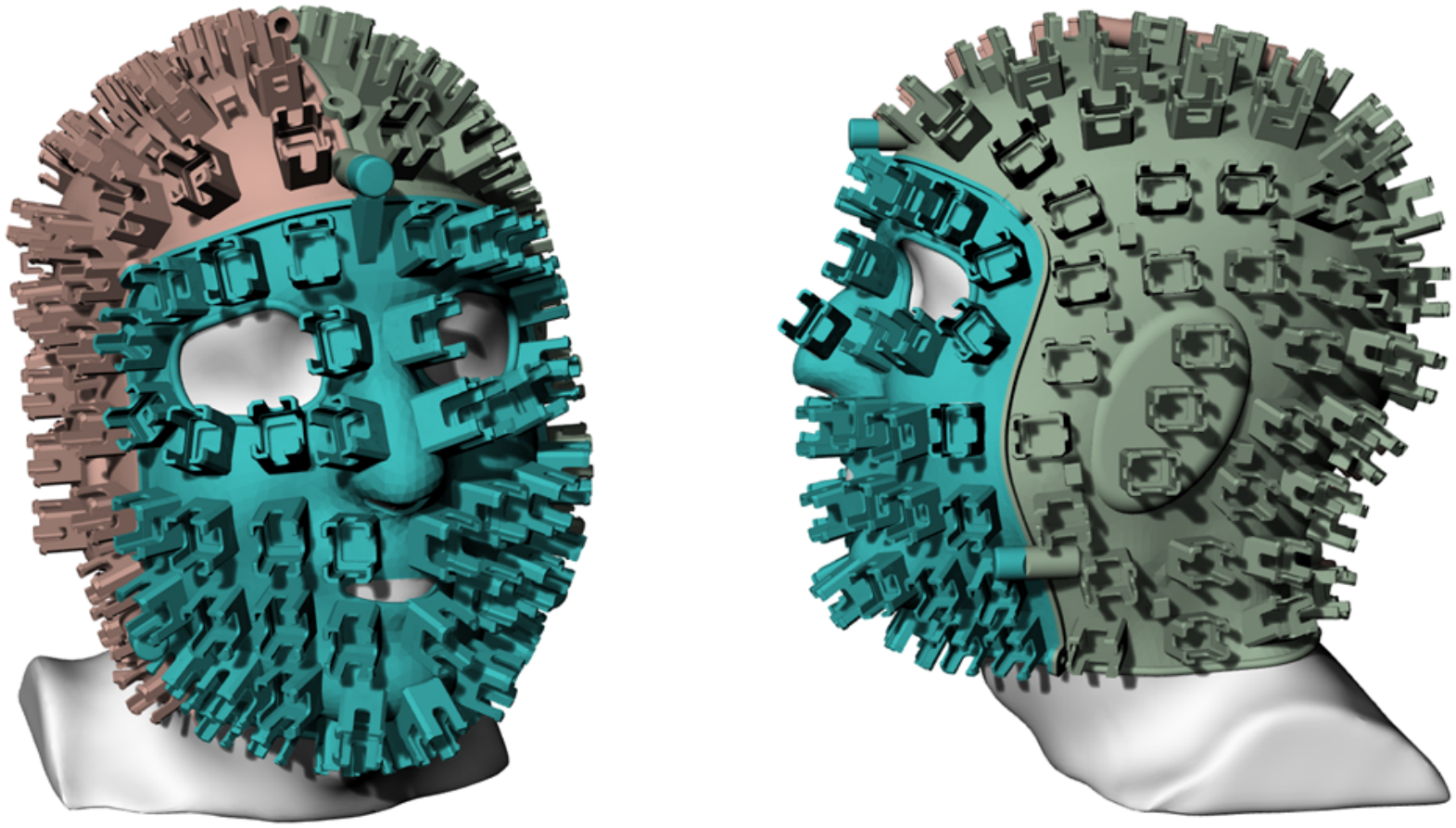
3D design of the whole-head OP-MEG sensor array. In addition to conventional sensor positions over the scalp, the design extends to the face and neck. The faceplate is removable, and the two halves of the helmet are joined using pins. The model is provided for illustration; the simulated sensor positions employed in the present study do not correspond exactly to those shown in the illustration.

To define sensor locations, we used the SPM toolbox (Litvak et al., 2011) to ray-cast from a cylindrical grid surrounding the entire head mesh onto the head surface, with rays projected radially inward toward the centre of the head. Candidate locations were defined by the first intersection of each ray with the head mesh, retaining only non-tangential intersections, and the resulting points were filtered to enforce a minimum inter-sensor distance of 20 mm. Final sensor locations were displaced by 10 mm outward along the local scalp normal to account for a typical sensor-to-scalp distance.

For each sensor location, three orthogonal sensor orientation vectors were defined to simulate triaxial OP-MEG sensors. Throughout this manuscript, we refer to each sensitive axis as a separate channel. The radial orientation was defined along the local surface normal. To define the first tangential orientation, a global reference direction along the superior-inferior axis was projected into the tangent plane perpendicular to each sensor’s radial axis. The second tangential orientation was obtained by the cross-product of the radial and first tangential vectors. Each sensor was modelled as a single point in space (i.e. there was no integration of the magnetic field across the cell).

The resulting whole-head sensor array contained 224 triaxial sensors with an average spacing of 24.79 mm (SD = 2.82 mm).

To obtain the scalp-only sensor array configuration aligned with the whole-head array, sensors covering the face and neck were removed from the whole-head array. Specifically, sensors over the face and neck were excluded using coordinate-based thresholds in MNI space (face: y > -10 mm, and z < -20 mm; neck: z < -70 mm). The resulting scalp-only sensor array contained 123 triaxial sensors with an average spacing of 25.48 mm (SD = 3.14 mm).

### 2.2. Anatomical head models

Three head models were developed for the current study (Figure 2): a tetrahedral six-compartment head model (scalp, skull, cerebrospinal fluid, grey matter, white matter, and subcortical areas) for use with the FEM, a triangulated surface three-compartment head model (scalp, outer skull, inner skull) for use with the BEM, and a triangulated surface one-compartment head model (inner skull only) for use with the Nolte Corrected Sphere (NCS) method. The compartment boundaries for all head models were based on the highly detailed segmentations provided by the *New York Head* (https://www.parralab.org/nyhead/). The New York Head is based on the ICBM152 anatomical template (Fonov et al., 2009) - a non-linear average of 152 adult human brains, which was extended down to the neck using an additional average of 26 subjects (Y. Huang et al., 2016). This model has been shown to outperform arbitrary reference heads and match the performance of individualised BEM head models in terms of transcranial electric stimulation (TES) targeting accuracy (Y. Huang et al., 2016).

**Figure 2.**
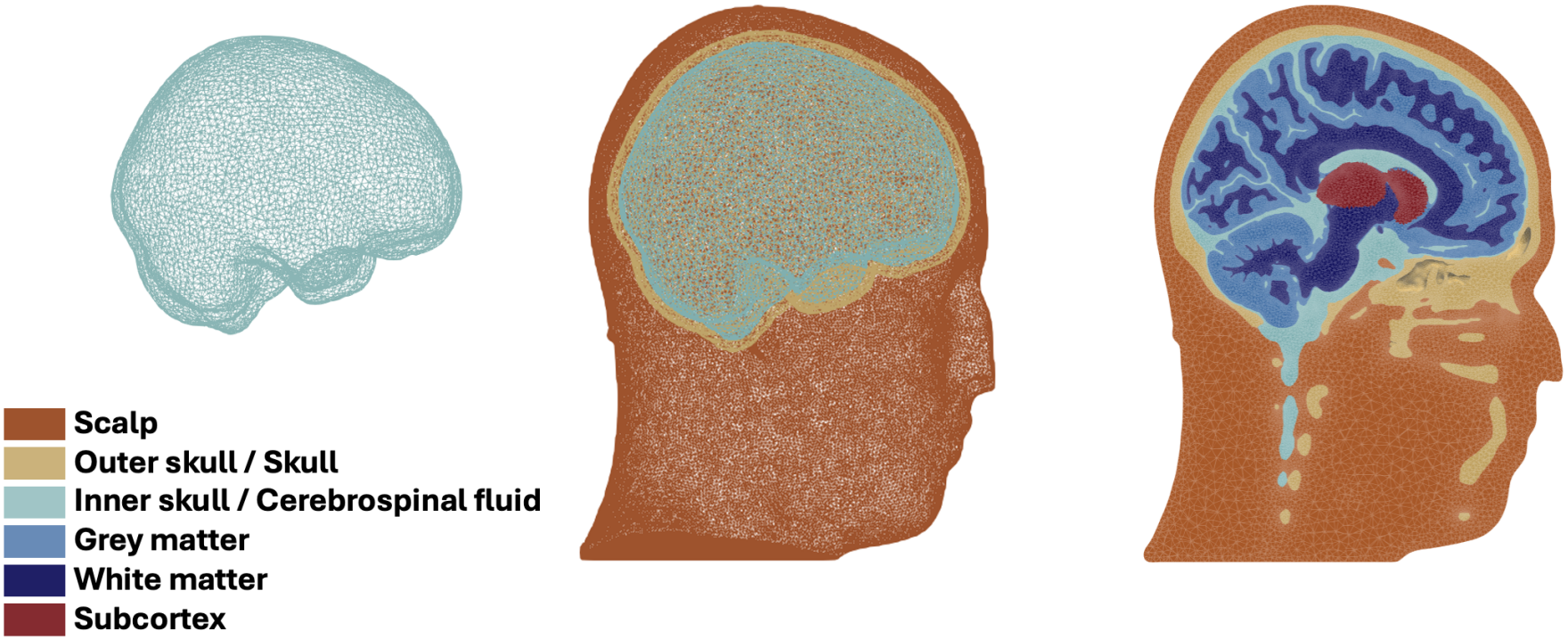
Anatomical head models. **(Left)** Triangulated mesh of the inner skull surface, used with the Nolte Corrected Sphere (NCS) method. (**Middle**) Triangulated mesh of the scalp, outer skull, and inner skull surfaces, used with the Boundary Element Method (BEM). (**Right**) Tetrahedral volumetric six-compartment head model: scalp, skull, cerebrospinal fluid, grey matter, white matter, and subcortical areas, used with the Finite Element Method (FEM).

The model has also been used in previous E/MEG sensitivity analyses (Vorwerk et al., 2024, 2025). Given the goal of the present study to assess sensitivity for difficult-to-image brain areas, we performed additional subcortical segmentation using the Melbourne Subcortex Atlas (Tian et al., 2020), which provides a detailed topographic organisation of the subcortex (Scale IV: 62 bilateral regions, i.e. 31 per hemisphere) based on functional connectivity gradients.

Where necessary, segmentations were modified to ensure a minimal thickness of the grey matter of 2.5 mm. Ethical approval and informed consent for the images included in the creation of the New York Head were obtained from all subjects at the original scanning sites (Fonov et al., 2009; Y. Huang et al., 2016). The fully anonymised segmentations and atlases used in the current study are publicly available, such that no further ethics approval was required.

To generate the volumetric head model for the FEM forward solution, a tetrahedral head mesh was generated with SimNIBS 4 (https://simnibs.github.io/simnibs; Puonti et al., 2020), consisting of 3,473,632 nodes and 20,703,247 elements. All compartments were modelled with isotropic tissue conductivities: white matter 0.14 S/m, grey matter 0.33 S/m, CSF 1.79 S/m, skull 0.008 S/m, scalp 0.43 S/m (Akhtari et al., 2002; Dannhauer et al., 2011; Haueisen,

Ramon, et al., 1997; Hoekema et al., 2003; Ramon et al., 2004). Since the Melbourne Subcortex Atlas delineates grey matter nuclei, subcortical areas were assigned grey matter conductivity values (i.e. 0.33 S/m). The compartments of the eyeballs were assigned the same conductivity value as the CSF (i.e. 1.79 S/m). While it should be noted that this is a simplifying approximation, as the eyes are usually modelled with separate ocular compartments with varying conductivity values (Lindenblatt & Silny, 2001), additional simulations confirmed that alternative eyeball conductivities had minimal influence on the forward solution, with median differences in magnetic field magnitude below 0.1% across all source spaces (see Appendix Table A1).

To generate the head model for the BEM and NCS forward solutions, the New York Head NIfTI tissue segmentations were processed in FieldTrip (Oostenveld et al., 2011) and Iso2Mesh (Fang & Boas, 2009). Specifically, the tissue segmentations were converted to binary tissue masks using FieldTrip’s *ft_volumesegment*. The binary masks were then used to construct surface meshes for the scalp, outer skull, and inner skull using Iso2Mesh via FieldTrip’s *ft_prepare_mesh* function. The integrity of the initial surface meshes was tested and, where necessary, repaired using the Iso2Mesh function *meshcheckrepair*, including removal of isolated nodes and of duplicate nodes and vertices, and correction of non-manifold vertices. Thereafter, each surface mesh was resampled using the Iso2Mesh function *meshresample*. The resulting triangulated head model consisted of three non-intersecting compartments which were modelled with 10,000 vertices each. Conductivity values for the BEM head model were set to align with the values employed for the FEM head model to allow for comparison between forward solutions, i.e.: brain (0.33 S/m), skull (0.008 S/m), scalp (0.43 S/m). The same inner skull surface mesh was employed with both BEM and NCS.

### 2.3. Source spaces

To evaluate source detectability for both superficial and deep sources, we modelled three source spaces: a cortical surface, a subcortical volume, and a cerebellar volume. Due to the symmetry of the New York Head, source-space construction was restricted to the left hemisphere.

For the cortical source space, 34,873 dipolar sources were distributed evenly spaced along a central surface in between the inner and outer grey matter surfaces of the cortex, with source orientations along the surface normal of the nearest mesh vertex, approximately matching the predominant orientation of neocortical pyramidal cells, which are the main contributors to the measured magnetic field generated by cortical sources (Attal & Schwartz, 2013). To ensure numerical accuracy of the forward solutions, all sources were confirmed to completely lie within the grey matter compartment (Vorwerk et al., 2025).

For the subcortex the direction of neural currents is less clearly defined anatomically than for the neocortex, as it comprises volumetric grey matter nuclei, rather than cortical sheets (Attal et al., 2012; Tian et al., 2020). Following prior work (Attal et al., 2012; Krishnaswamy et al., 2017; Piastra et al., 2021), we therefore employed a volumetric source-space parcellation, distributing sources on a 3-mm Cartesian grid throughout the subcortical volumes defined by the Melbourne Subcortex Atlas, and defined three dipole orientation components along the Cartesian axes for each source location.

For the cerebellum, we employed the same volumetric approach, because the New York Head segmentation is an average of multiple MR images, and therefore does not sufficiently preserve the intricate folding of the cerebellar surface.

This approach yielded 1,032 source locations for the subcortical areas (amygdala, caudate nucleus, globus pallidus, hippocampus, nucleus accumbens, putamen, thalamus) and 2,252 source locations for the cerebellum, with three dipole orientation components for each source location.

### 2.4. Forward models

The reference MEG forward simulations for the six-compartment tetrahedral volumetric head model were calculated with the FEM employing the multipole approach (Vorwerk et al., 2019), as implemented in the DUNeuro toolbox (Schrader et al., 2021).

To evaluate the benefit of greater forward model complexity, two simpler forward models were calculated. For the three-compartment triangulated surface head model the forward solution was calculated with the BEM employing the linear collocation approach (Stenroos & Nenonen, 2012) as implemented in the Helsinki BEM toolbox (http://becs.aalto.fi/BEM/). To ensure numerical stability of the BEM, we followed the recommendation by Haueisen et al. (Haueisen, Böttner, et al., 1997) and shifted sources close to the inner skull boundary inward (i.e. along the vector from the nearest surface point toward the source location) until they reached a distance of at least 0.5 triangle side lengths (TSL). This resulted in an average correction of 0.57 mm (SD = 0.43 mm) applied to a total of 3,167 sources (i.e. 8.3% of all sources).

Finally, a NCS forward solution was computed via the FieldTrip toolbox (Oostenveld et al., 2011), based on only the triangulated inner skull surface. The same corrected source locations were used for computation of both the BEM and NCS forward solutions. For the FEM forward solution, however, the uncorrected source locations were used.

### 2.5. Evaluation of sensor array configurations

In the first part of our analysis, we employed signal-to-noise ratio (SNR) and total information capacity calculations to assess whether extended OP-MEG sensor arrays – with additional sensors placed in the front of the face and lower down the neck – meaningfully improve source detectability.

SNR provides an estimate of sensitivity to neural sources, accounting for source characteristics (amplitude, location, orientation), sensor array design (number of sensors, sensor location/orientation), and sensor-level noise, which can include environmental and measurement noise as well as ongoing background brain activity (Goldenholz et al., 2009; Hillebrand & Barnes, 2002).

Total information capacity, in contrast, quantifies the amount of independent information captured by the entire sensor array, accounting for sensor configuration, noise level, and redundancy between sensor lead fields (Iivanainen et al., 2017; Kemppainen & Ilmoniemi, 1989; Roos et al., 2026).

All analyses were conducted for radial channels only, using the FEM reference forward solution. The radial sensor orientation is the standard sensor arrangement in both cryogenic MEG and single-axis OP-MEG arrays and the principal focus of this analysis was to evaluate the benefit of extended sensor coverage. The benefit of triaxial sensors was evaluated in a subsequent analysis as described in Section 2.7.

#### 2.5.1. Signal-to-noise ratio

For each dipolar source *i* we computed the SNR in decibels following Goldenholz et al. (2009). Because our study involved the comparison of arrays with different numbers and spatial distributions of sensors, we focused the SNR estimate on the principal extrema of the field topography. This allowed us to compare source sensitivity in terms of the strongest measurable signals, while the benefits of increased spatial sampling were assessed separately through total information capacity. Specifically, for each source, we calculated the mean signal power across the positive and negative lead field extrema, normalised by the sensor noise variance, and expressed the resulting SNR in decibels as

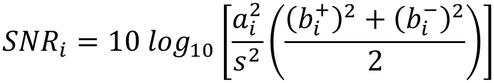

where *a_i_* is the source amplitude, *b_i_^+^* and *b_i_^-^* are the lead field values for source *i* at the sensors corresponding to the maximum and minimum lead field values, and *s^2^* is the noise variance. For all sources, the source amplitude was set to 10 nAm, reflecting the typical equivalent current dipole strength due to the joint activation of tens of thousands of neurons (Goldenholz et al., 2009; Hämäläinen et al., 1993). The noise variance *s^2^* was assumed to be 1*e*4 fT^2^, corresponding to a white noise level of 10fT/√Hz over a 100 Hz bandwidth. This value was chosen to reflect the pre-stimulus baseline sensor amplitudes in a typical OP-MEG recording observed in our lab. It should be noted that the of choice of the source amplitude *a* and the noise variance *s^2^* are only relevant for the estimation of absolute SNR values, whereas all other metrics independent of the choice of *a* and *s^2^*.

To compare the sensitivity of the whole-head sensor array to the standard scalp-only sensor array, we computed the differential SNR (ΔSNR), defined as:

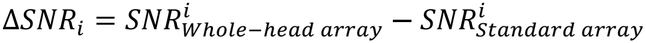

for each dipolar source *i.* It should be noted that ΔSNR is independent of the assumed dipole strength and sensor noise variance, as both factors cancel when calculating the difference in SNR between sensor configurations.

As noted above, in subcortical regions there is no dominant orientation of neural currents. Therefore, we employed an approach proposed by Huang et al. (2007), which utilises singular value decomposition (SVD) to project the simulated lead fields (i.e. three lead fields per subcortical source location) onto two quasi-tangential and one quasi-radial component (quasi, as radial and tangential directions are only approximately defined in a non-spherical head model). The same approach was applied to the cerebellar source space (see above). For SNR comparisons for subcortical and cerebellar sources, we averaged the absolute values of the two quasi-tangential components, to obtain a single measure per source location. This approach provides a single estimate of the dominant direction and amplitude of source activity, irrespective of direction of primary current flow.

#### 2.5.2. Total information capacity

Total information capacity for each sensor configuration and source region was calculated following the methodology described in Iivanainen et al. (2017) and Roos et al. (2026).

To compare information capacity between sensor arrays under equal noise conditions, we assumed equal, uncorrelated sensor noise, with unit variance. A normalised signal covariance matrix was constructed from the lead field matrix of each sensor array. Eigenvalue decomposition was then employed to identify orthogonal measurement components in sensor space, with the corresponding eigenvalues representing the signal power in each component, relative to the assumed unit noise variance. Finally, total information capacity was calculated by summing the Shannon information across these components:

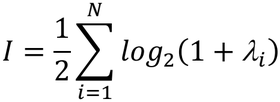

where *N* is the number of channels and *λ_i_* is the eigenvalue of the *i*-th orthogonal measurement component.

To compare the total information capacity of the whole-head sensor array to the standard scalp-only sensor array, we computed total information gain, defined as:

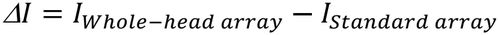

Normalisation of the signal covariance matrices was performed separately for each source region. The normalisation factor was determined from the reference-array lead fields, such that the mean signal power per source location, summed across all array channels and modelled dipole orientations, equalled 1. The same normalisation factor was then applied to the lead field matrix of the to-be-tested array to preserve differences in sensitivity between arrays.

For the total information capacity calculation for subcortical and cerebellar sources, the original lead fields for all three orthogonal dipole orientations (x, y, z) were retained as separate source components, allowing their total contribution per source location to be captured.

### 2.6. Evaluation of forward solutions

In the second part of our analysis, we employed two complementary metrics to assess whether source imaging with OP-MEG – particularly that of deep sources – benefits from increased forward model complexity, i.e. to account for more complex field propagation patterns, for example, due to the structures between face and brain, such as the nasal cavities and the eyeballs. Specifically, we computed the relative difference measure (RDM), as a measure of signal topography differences, and the magnitude error (MAG%), as a measure of signal amplitude differences (Meijs et al., 1989; see also Vorwerk et al., 2025) between models.

For the subcortex and cerebellum, the raw lead fields of the three Cartesian dipole orientation components per source location were stacked into a single vector before computation of RDM and MAG%.

All comparisons between forward solutions were performed for the whole-head sensor array only. Unless stated otherwise, and as in the previous analysis, only radial channels were included.

#### 2.6.1. Relative difference measure

The RDM measures the Euclidean distance between the normalised lead field topographies, independent of their amplitude. RDM was computed as:

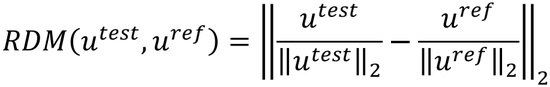

where *u^test^* is the lead field from a forward solution to be evaluated and *u^ref^* is the lead field from a reference forward solution. RDM measures the topographical error between two forward solutions and is bounded between 0 (identical topography) and 2 (inverted topography).

#### 2.6.2. Magnitude error

The MAG% was computed as:

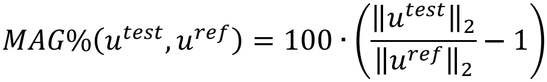

where *u^test^* is the lead field from a forward solution to be evaluated and *u^ref^* is the lead field from a reference forward solution. MAG% ranges from -100% to +∞, whereby a negative value corresponds to a signal amplitude reduction (with -100% corresponding to no signal), 0% corresponds to equal signal amplitude, and positive values correspond to a signal amplitude increase.

### 2.7. Evaluation of triaxial OP-MEG sensors

In the third part of our analysis, we assessed whether triaxial sensors increase source detectability, relative to traditional single-axis sensors. For this purpose, we computed the signal gain and total information capacity gain between the triaxial and radial-only sensor arrays.

Total information capacity gain was computed following the methodology described above.

Signal gain measures the percentage change in lead field strength, calculated separately for each source using the L2 norm across sensors, as

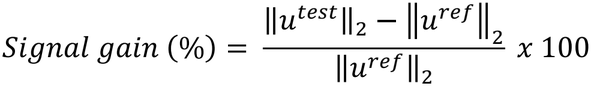

where *u^test^* is the lead field matrix for the triaxial sensor array and *u^ref^* is the lead field matrix for the radial-only sensor array.

Moreover, tangential component measurements have been reported to be more sensitive to volume currents than radial component measurements and may therefore benefit from increased head model accuracy (Iivanainen et al., 2017). To investigate this, we additionally compared forward-model discrepancies (RDM and MAG%) between radial and tangential channels.

Unless otherwise specified, analyses involving triaxial OP-MEG sensors were performed using the whole-head sensor array with FEM forward solution.

### 2.8. Evaluation of source depth and orientation

In addition to the main analyses, we assessed whether source detectability and imaging accuracy comparisons were influenced by source depth and orientation. The effect of source depth was assessed for all source spaces, whereas the effect of source orientation was assessed for cortical sources only, as only cortical source orientations were anatomically informed. Source depth and orientation were computed following (Haueisen et al., 2012; Matsubara et al., 2026; Piastra et al., 2021). Source depth was computed as the distance between the source location and the closest point on the inner skull surface. Source orientation was computed as the angle between each source orientation vector and the nearest inner skull surface normal vector; angles were folded into the 0-90° range, where 90° corresponds to a perfectly tangential source orientation relative to the inner skull, whereas 0° corresponds to perfectly radial.

## 3. Results

### 3.1. Extended sensor arrays improve detectability of difficult-to-image sources

We first assessed source detectability improvements due to extended sensor array configurations, as measured by the ΔSNR between the typical scalp-only and the whole-head sensor array configuration, additionally covering the face and the lower neck. For both array configurations, the forward solutions were calculated with the reference FEM forward model only, because of the FEM’s higher numerical accuracy and anatomical detail compared to the BEM and NCS.

For all modelled sources, the whole-head sensor array yielded SNR values that were either higher or identical to those obtained with the scalp-only array. For the cortical source region (Figure 3), the whole-head sensor array configuration yielded SNR improvements in 25.6% of cortical sources (median improvement = 1.09 dB; Median Absolute Deviation [MAD] = 0.55 dB; 90th percentile [P90] = 1.34 dB). For the remaining 74.4% of cortical sources, SNR remained unchanged, because the sensors measuring the field extrema were included in both arrays. Improvements were particularly extensive for lateral orbitofrontal (96.4%; 1.23 dB; MAD = 0.69 dB; P90 = 3.60 dB) and medial orbitofrontal (90.8%; 1.99 dB; MAD = 0.69 dB; P90 = 2.98 dB), parahippocampal (93.9%; 1.39 dB; MAD = 0.29 dB; P90 = 1.87 dB), and entorhinal regions (90.0%; 0.69 dB; MAD = 0.48 dB; P90 = 2.27 dB), as well as rostral anterior cingulate cortex (86.3%; 1.85 dB; MAD = 1.18 dB; P90 = 3.43 dB). Widespread improvements were also observed in the inferior temporal cortex (77.6%; 1.06 dB; MAD = 0.53 dB; P90 = 2.15 dB) and insula (69.0%; 1.17 dB; MAD = 0.59 dB; P90 = 2.40 dB). In contrast, only limited improvements were observed in occipital (2.4%; 0.37 dB; MAD = 0.21 dB; P90 = 0.00 dB) and parietal cortical regions (0.1%; 0.19 dB; MAD = 0.13 dB; P90 = 0.00 dB). A comprehensive overview of cortical SNR improvements is provided in Appendix Table A2.

**Figure 3.**
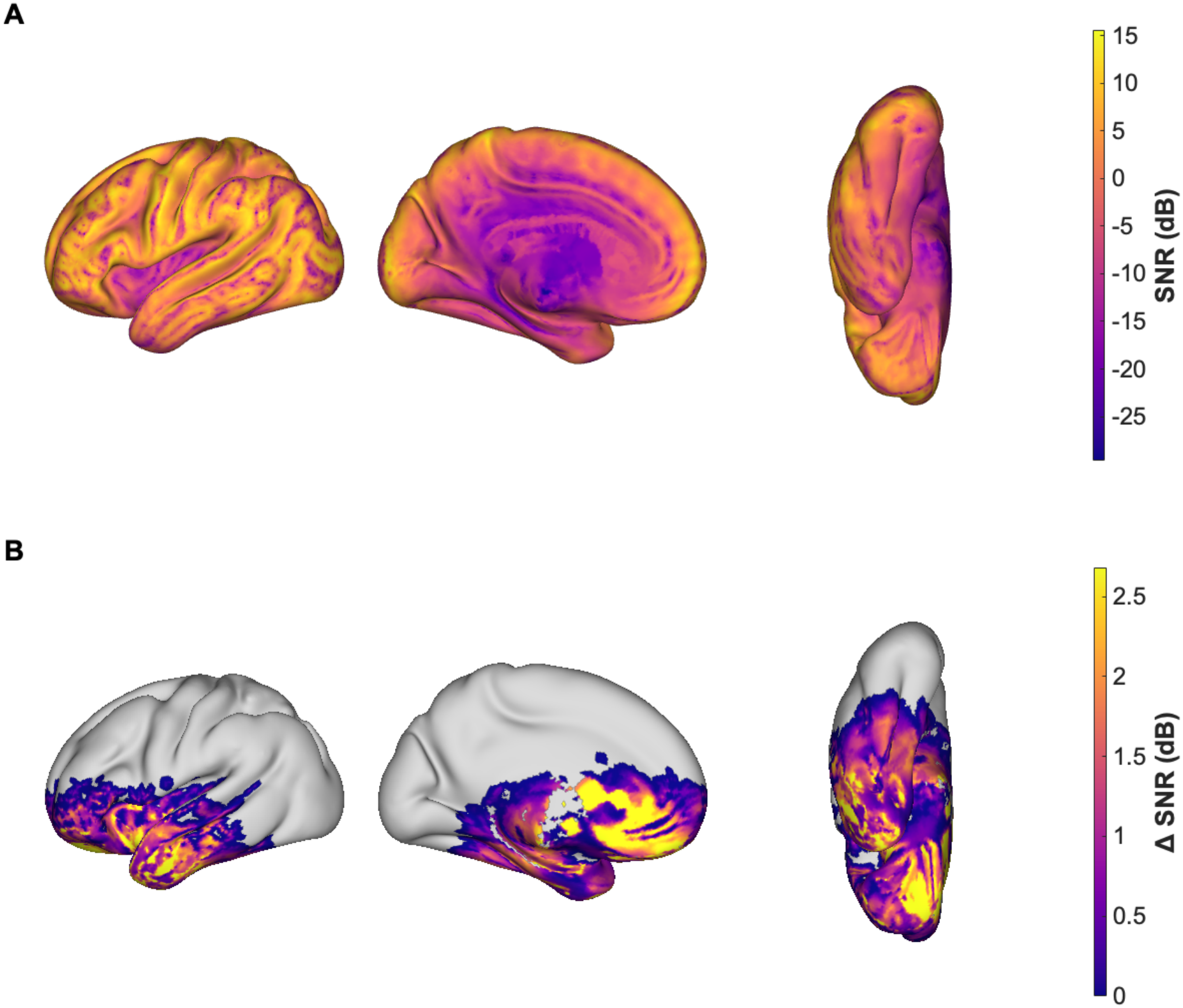
Spatial distribution of SNR for cortical sources. Whole-head sensor array SNR **(A)** and ΔSNR **(B)** between the whole-head and scalp-only sensor arrays. Results are projected onto an inflated cortical surface to improve anatomical visibility. Views are shown from left to right: lateral, medial, and ventral. Only positive SNR differences are highlighted in (B). The colour scale for SNR differences is capped at the 90th percentile of positive SNR differences, with higher values displayed at the maximum colour intensity. Results are shown for radial channels only; the corresponding results for triaxial measurements are provided in Appendix Figure A1.

For subcortical sources, 36.6% of source locations showed an improvement in SNR (median improvement = 0.49 dB; MAD = 0.26 dB; P90 = 0.75 dB; n = 1,032), with the magnitudes of SNR increase generally more modest than those observed in the cortex. As in the cortex, SNR for the remaining 63.4% of subcortical sources remained identical, because the sensors measuring the field extrema were already included in the scalp-only array. The highest proportion of sources showing improvement was observed in the nucleus accumbens (70.0%; median improvement = 0.63 dB; MAD = 0.24 dB; P90 = 0.95 dB; n = 40), followed by the thalamus (51.9%; 0.49 dB; MAD = 0.22 dB; P90 = 0.75 dB; n = 341). Within the thalamus, improvements were particularly widespread in the ventral posterior subdivision (95.9%; 0.71 dB; MAD = 0.16 dB; P90 = 1.05 dB). Improvements were also observed in the putamen (40.4%; 0.54 dB; MAD = 0.36 dB; P90 = 1.00 dB; n = 265) and caudate (36.3%; 0.62 dB; MAD = 0.28 dB; P90 = 1.03 dB; n = 102), particularly in the posterior putamen (53.3%; 0.81 dB; MAD = 0.38 dB; P90 = 1.22 dB). In contrast, improvements were less widespread in the hippocampus (15.8%; 0.23 dB; MAD = 0.09 dB; P90 = 0.20 dB; n = 165) and globus pallidus (13.6%; 0.08 dB; MAD = 0.04 dB; P90 = 0.06 dB; n = 22), while no sources in the amygdala showed an SNR improvement (P90 = 0.00 dB; n = 97). A comprehensive overview of subcortical SNR improvements is provided in Appendix Table A3.

**Figure 4.**
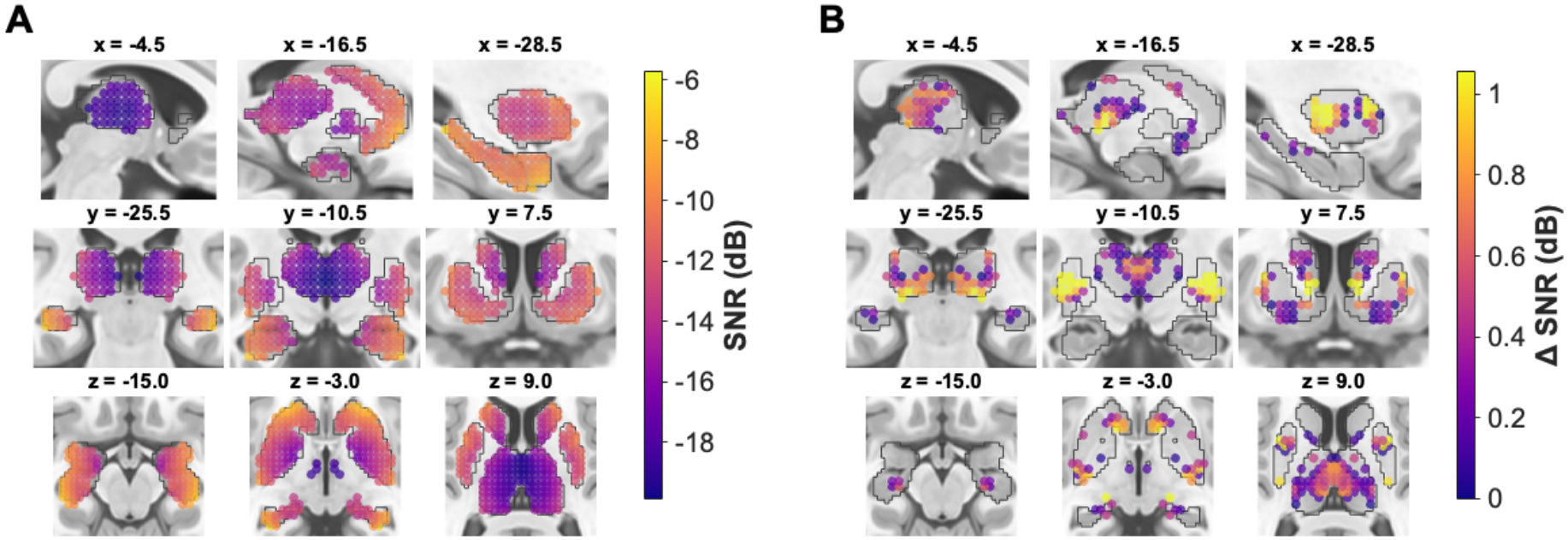
Spatial distribution of SNR for subcortical sources. Whole-head sensor array SNR **(A)** and ΔSNR **(B)** between the whole-head and scalp-only sensor arrays. The three rows in each panel show sagittal, coronal, and axial sections, respectively. Slice coordinates are indicated in MNI space (mm). The ICBM152 structural MRI serves as the anatomical background, with subcortical region boundaries outlined in black. Only positive SNR differences are highlighted in (B). The colour scale for SNR differences is capped at the 90th percentile of positive SNR differences, with higher values displayed at the maximum colour intensity. Results are shown for radial channels only; the corresponding results for triaxial measurements are provided in Appendix Figure A2.

Finally, for the cerebellum, the whole-head sensor array yielded an SNR improvement for 15.6% of cerebellar sources (median improvement = 0.87 dB; MAD = 0.62 dB; P90 = 0.52 dB; n = 2,252), while again the SNR for the remaining 84.4% was identical with both arrays. Improvements were more widespread in the vermis (23.6%; median improvement = 1.08 dB; MAD = 0.60 dB; P90 = 1.32 dB; n = 225) than in the hemispheric cerebellum (14.8%; 0.82 dB; MAD = 0.58 dB; P90 = 0.41 dB; n = 2,027). Within the vermis, the highest proportions of sources showing improvement were observed in lobules VIII–X (33.3%; 1.08 dB; MAD = 0.47 dB; P90 = 1.54 dB; n = 57) and lobules I–V (31.5%; 1.13 dB; MAD = 0.76 dB; P90 = 2.03 dB; n = 108), whereas no SNR improvements were observed in vermal lobules VI–VII (P90 = 0.00 dB; n = 60). A comprehensive overview of cerebellar SNR improvements is provided in Appendix Table A4.

**Figure 5.**
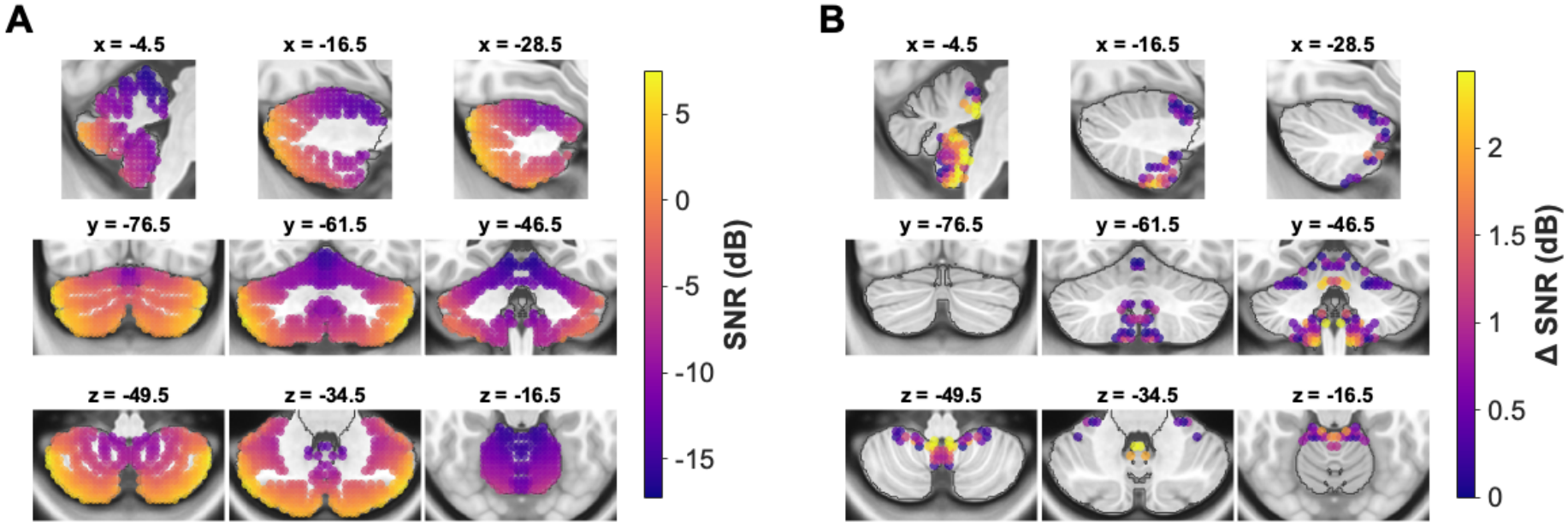
Spatial distribution of SNR for cerebellar sources. Whole-head sensor array SNR **(A)** and ΔSNR **(B)** between the whole-head and scalp-only sensor arrays. The three rows in each panel show sagittal, coronal, and axial sections, respectively. Slice coordinates are indicated in MNI space (mm). The ICBM152 structural MRI serves as the anatomical background, with cerebellar region boundaries outlined in black. Only positive SNR differences are highlighted in (B). The colour scale for SNR differences is capped at the 90th percentile of positive SNR differences, with higher values displayed at the maximum colour intensity. Results are shown for radial channels only; the corresponding results for triaxial measurements are provided in Appendix Figure A3.

In addition to SNR improvements, adding face and neck sensors also increased the total information capacity of the sensor array (Table 1). Capacity increased from 207.82 to 231.54 bits/sample for cortical sources, from 26.80 to 31.62 bits/sample for subcortical sources, and from 37.84 to 43.15 bits/sample for cerebellar sources. Thus, after accounting for sensor arrangement, sensor noise level, and overlap between sensor lead fields, the whole-head array provided 11.4% more information per sample for cortical sources, 18.0% more for subcortical sources, and 14.0% more for cerebellar sources.

**Table 1.** Total information capacity for the whole-head sensor array and the scalp-only sensor array. Absolute capacities (bits/sample) depend on the number of modelled sources and are therefore not directly comparable between regions. For each comparison, mean source power for the reference array (here, the scalp-only sensor array) was scaled to 1. The same normalisation factor was applied to the test array (here, the whole-head sensor array) to preserve relative sensitivity differences. Both arrays were simulated with radial channels only.

| **Source region** | **Scalp-only array capacity (bits/sample)** | **Whole-head array capacity (bits/sample)** | **Information gain (bits/sample)** | **Relative gain (%)** |
|---|---|---|---|---|
| Cortex | 207.82 | 231.54 | 23.72 | 11.41 |
| Subcortex | 26.80 | 31.62 | 4.81 | 17.96 |
| Cerebellum | 37.84 | 43.15 | 5.30 | 14.01 |

Analysis of the influence of source depth and orientation indicated that SNR differences between the whole-head and scalp-only array configurations were largely independent of both factors (see Appendix Figure A4 & Figure A5).

### 3.2. Forward solution complexity matters

In the second part of the analysis, we assessed whether source imaging with OP-MEG – particularly that of deep sources – benefits from increased forward model complexity by comparing the lead fields from a single-compartment Nolte Corrected Sphere (NCS) forward solution and a three-compartment Boundary Element Method (BEM) forward solution to a six-compartment Finite Element Method (FEM) reference solution. All forward solution comparisons were conducted for radial channels only.

Results indicated that, overall, the BEM forward solution exhibited greater topographical similarity to the FEM reference than the NCS across all three source regions, while amplitude differences were more region-dependent.

The FEM-BEM comparison showed broadly similar sensor-level spatial patterns across all three source spaces, with median RDM values of 0.21 (MAD = 0.09) in the cortex, 0.32 (MAD = 0.05) in the subcortex, and 0.32 (MAD = 0.11) in the cerebellum, corresponding to cosine similarities of approximately 0.98, 0.95, and 0.95, respectively. However, a subset of sources exhibited considerably larger errors between forward solutions, as indicated by 95^th^ percentile RDM values of 0.82 for the cortex, 0.47 for the subcortex, and 0.79 for the cerebellum. The NCS showed overall greater topographical discrepancies relative to the FEM reference solution, while reproducing cortical field patterns more closely (median RDM = 0.27, MAD = 0.11) than subcortical (median RDM = 0.51, MAD = 0.08) and cerebellar field patterns (median RDM = 0.43, MAD = 0.13). However, similarly large deviations from the FEM reference solution were observed at the upper end of the RDM distributions across all three source spaces (95th percentile RDM: 0.97 in the cortex, 0.89 in the subcortex, and 0.92 in the cerebellum).

**Figure 6.**
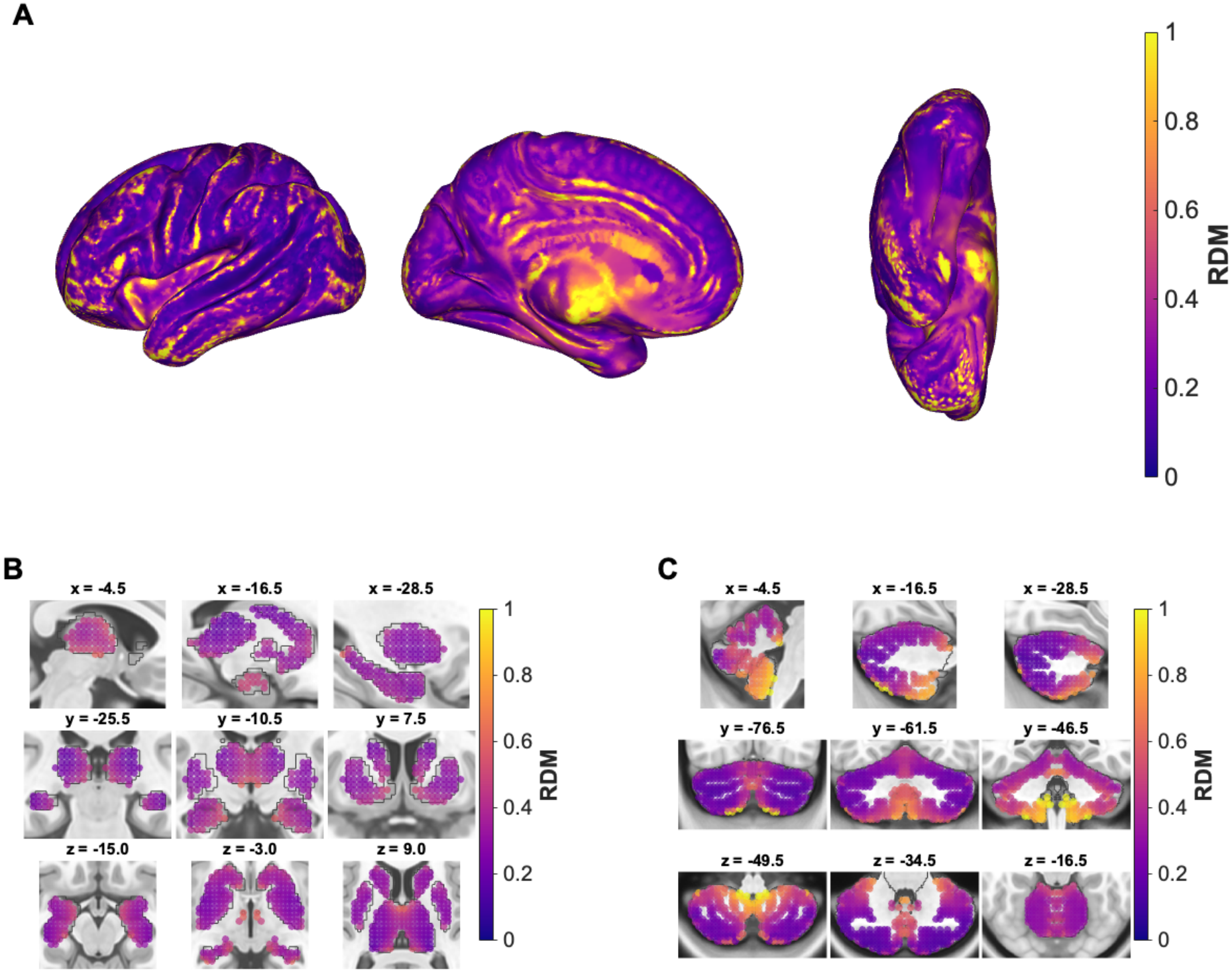
Topographical similarity – BEM vs. FEM. Relative difference measure (RDM) between lead fields computed using the Boundary Element Method (BEM) and the Finite Element Method (FEM), with FEM serving as the reference. **(A)** Cortex, shown on an inflated cortical surface with lateral, medial, and ventral views from left to right; **(B)** subcortex and **(C)** cerebellum, both shown on sagittal, coronal, and axial sections arranged from top to bottom. For the subcortex and cerebellum slice coordinates are indicated in MNI space (mm). The ICBM152 structural MRI serves as the anatomical background, with the corresponding anatomical regions outlined in black. For improved visibility, the colour scale is capped at an RDM value of 1, with higher values displayed at the maximum colour intensity. All comparisons were conducted using radial channels only.

**Figure 7.**
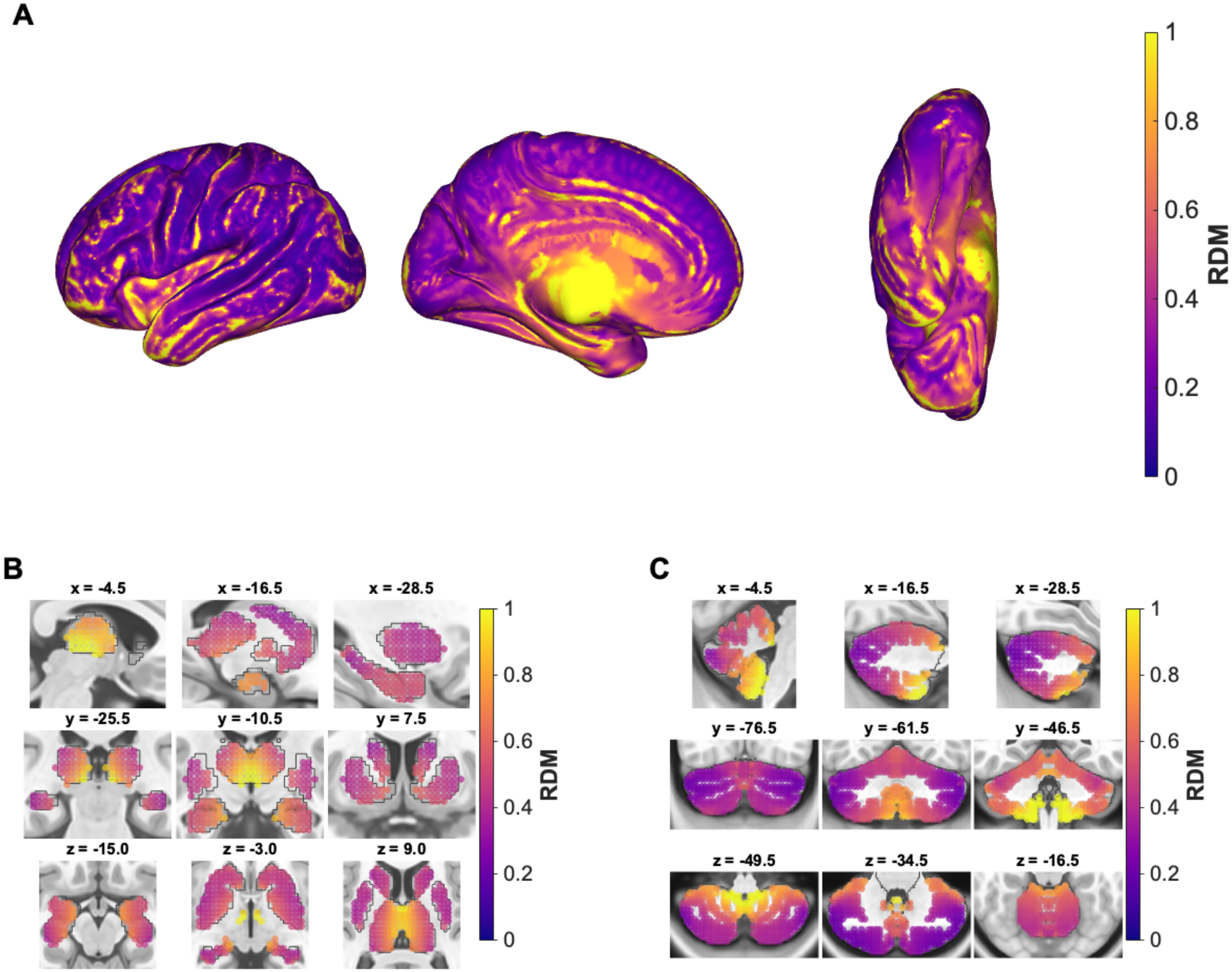
Topographical similarity – NCS vs. FEM. Relative difference measure (RDM) between lead fields computed using the Nolte Corrected Sphere (NCS) and the Finite Element Method (FEM), with FEM serving as the reference. **(A)** Cortex, shown on an inflated cortical surface with lateral, medial, and ventral views from left to right; **(B)** subcortex and **(C)** cerebellum, both shown on sagittal, coronal, and axial sections arranged from top to bottom. For the subcortex and cerebellum slice coordinates are indicated in MNI space (mm). The ICBM152 structural MRI serves as the anatomical background, with the corresponding anatomical regions outlined in black. For improved visibility, the colour scale is capped at an RDM value of 1, with higher values displayed at the maximum colour intensity. All comparisons were conducted using radial channels only.

Analysis of signal amplitude differences indicated that, relative to the FEM reference solution, both BEM and NCS on average overestimated signal amplitudes for the cortex (FEM–BEM: median MAG% = 5.14%, MAD = 22.28%; FEM–NCS: median MAG% = 5.35%, MAD = 22.21%), with the exception of some shallow regions on top of the gyri where sources are predominantly radially oriented and thus generate only weak MEG signals, dominated by volume currents. In contrast, signal amplitudes were underestimated in subcortical regions (FEM–BEM: median MAG% = -11.19%, MAD = 9.21%; FEM–NCS: median MAG% = -15.97%, MAD = 10.49%) and cerebellar regions (FEM–BEM: median MAG% = -11.99%, MAD = 9.26%; FEM–NCS: median MAG% = -5.37%, MAD = 7.37%).

**Figure 8.**
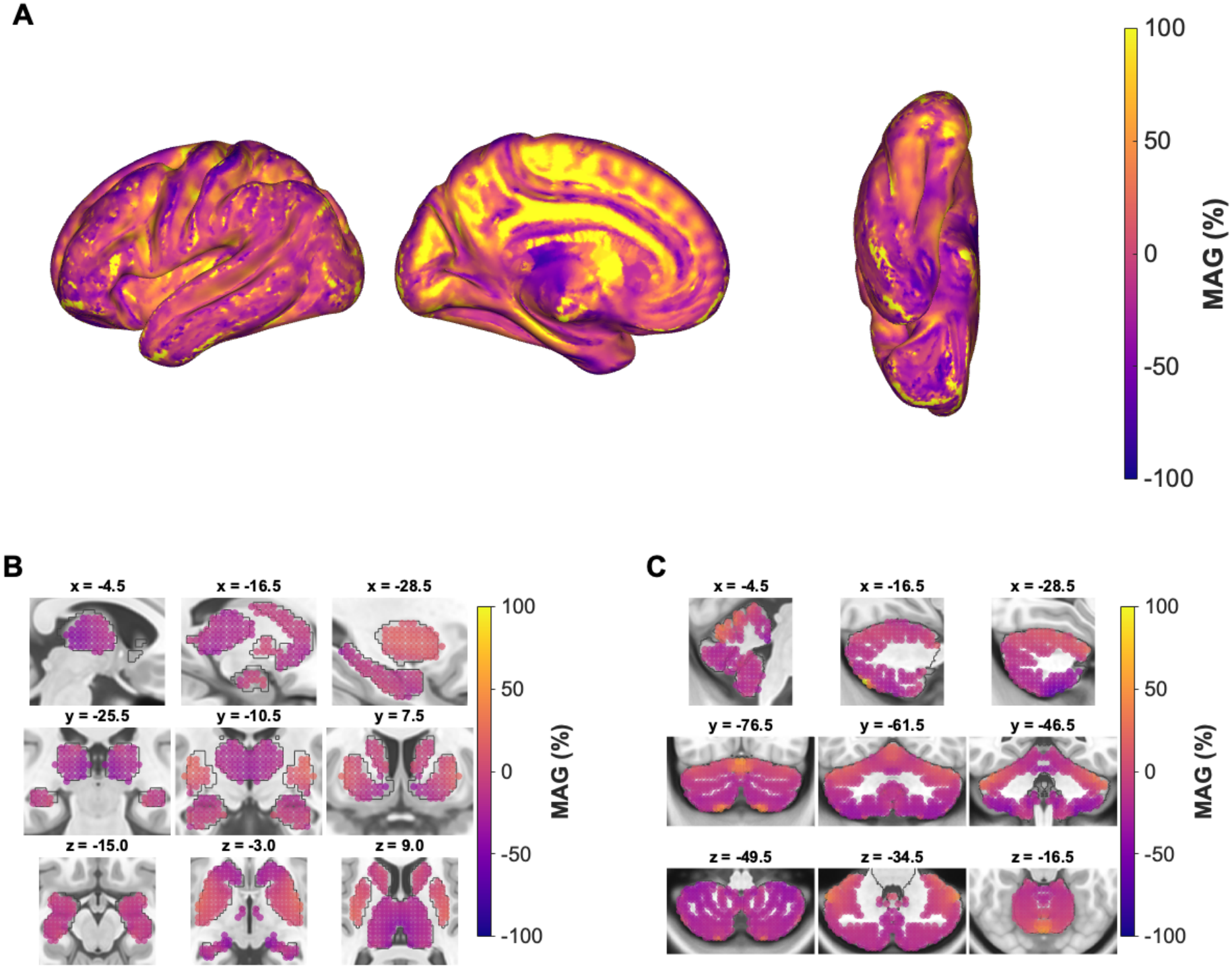
Signal amplitude differences – BEM vs. FEM. Magnitude error (MAG%) between lead fields computed using the Boundary Element Method (BEM) and the Finite Element Method (FEM), with FEM serving as the reference. **(A)** Cortex, shown on an inflated cortical surface with lateral, medial, and ventral views from left to right. **(B)** subcortex and **(C)** cerebellum, both shown on sagittal, coronal, and axial sections arranged from top to bottom. For the subcortex and cerebellum slice coordinates are indicated in MNI space (mm). The ICBM152 structural MRI serves as the anatomical background, with the corresponding anatomical regions outlined in black. All comparisons were conducted using radial channels only.

**Figure 9.**
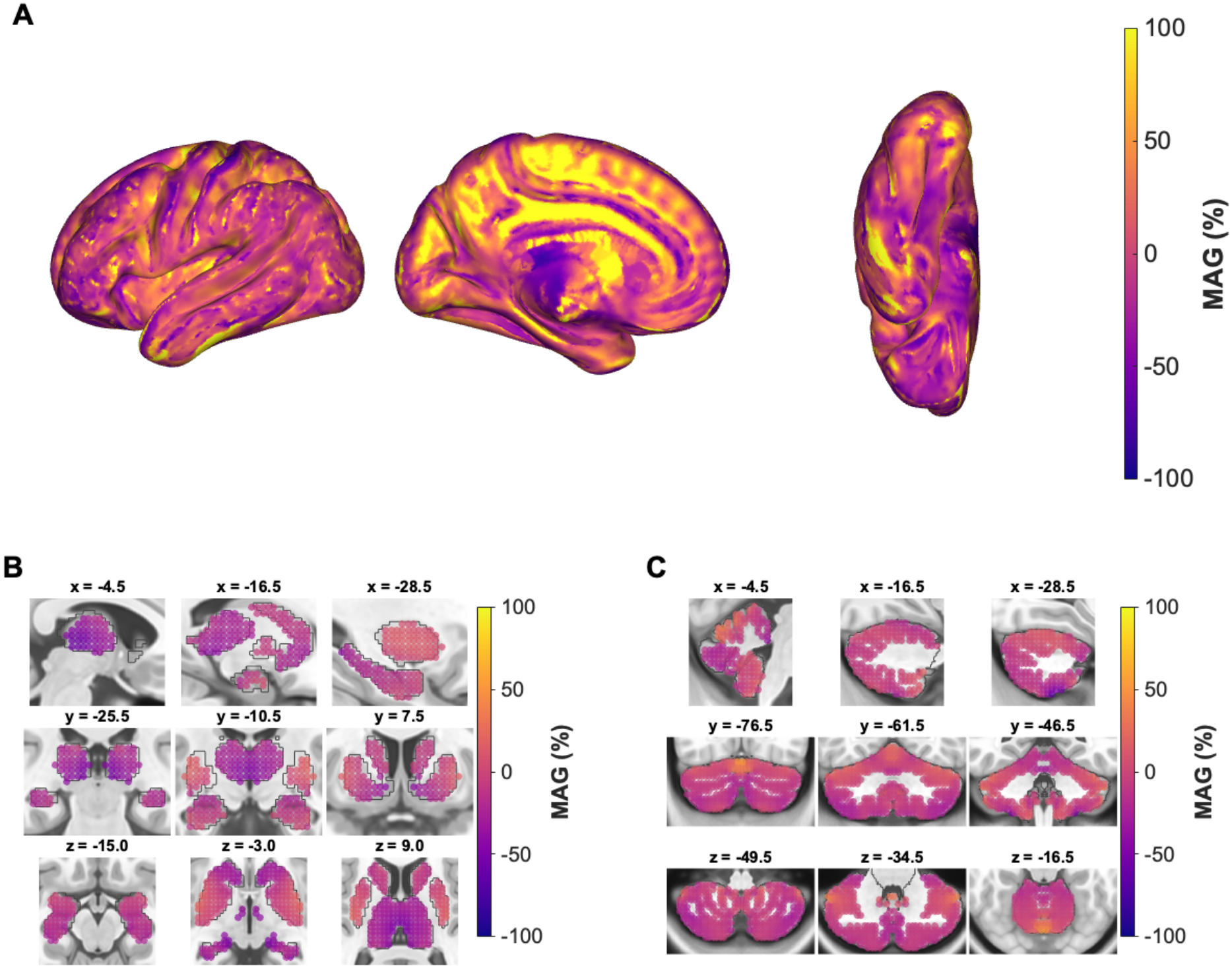
Signal amplitude differences – NCS vs. FEM. Magnitude error (MAG%) between lead fields computed using the Nolte Corrected Sphere (NCS) and the Finite Element Method (FEM), with FEM serving as the reference. **(A)** Cortex, shown on an inflated cortical surface with lateral, medial, and ventral views from left to right. **(B)** subcortex and **(C)** cerebellum, both shown on sagittal, coronal, and axial sections arranged from top to bottom. For the subcortex and cerebellum slice coordinates are indicated in MNI space (mm). The ICBM152 structural MRI serves as the anatomical background, with the corresponding anatomical regions outlined in black. All comparisons were conducted using radial channels only.

Analysis of the influence of source depth and orientation indicated that for the cortex, the largest topography differences between the BEM and the NCS relative to the FEM reference solutions were observed for quasi-radial sources and sources close to the inner skull boundary (Figure 10). Source depth and orientation were positively correlated within the cortex (Spearman *ρ* = 0.49), with shallower sources tending to be more radially oriented and deeper sources more tangentially oriented (Appendix Figure A6). RDM initially decreased with increasing source depth, reaching a minimum at approximately 5 mm, before gradually increasing again for deeper sources. The largest topographical errors were observed for sources with a predominantly radial orientation (0–15°; median RDM of 0.41 and 0.50 for FEM-BEM and FEM-NCS, respectively), whereas more tangentially oriented sources (75–90°) exhibited better agreement between forward solutions (median RDM of 0.17 and 0.21, respectively). For the subcortex and the cerebellum, no consistent relationship between RDM and source depth was observed (subcortex: FEM-BEM, *ρ* = -.33; FEM-NCS, *ρ* = .02; cerebellum: FEM-BEM, *ρ* = -.04; FEM-NCS, *ρ* = .18). The influence of source orientation was not a for the subcortex and cerebellum, as only the cortical source orientations were anatomically informed.

**Figure 10.**
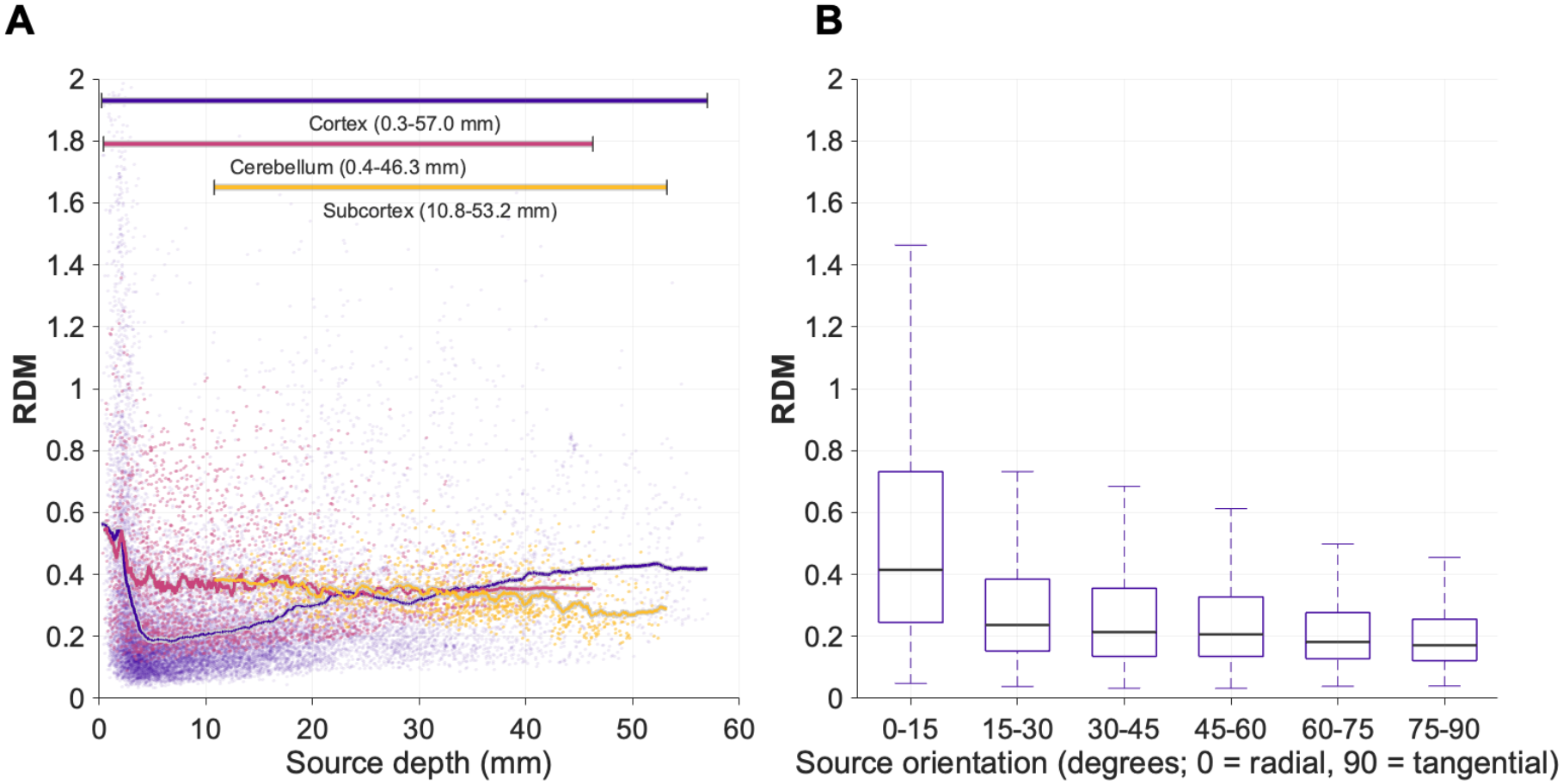
Effects of source depth and orientation on signal topography differences between BEM and FEM. Relative difference measure (RDM) between lead fields computed using the Boundary Element Method (BEM) and the Finite Element Method (FEM), with FEM serving as the reference. **(A)** RDM as a function of source depth (minimum distance to the inner-skull surface) for cortical, subcortical and cerebellar sources. Points represent individual sources, solid lines indicate moving averages, and horizontal bars show the depth range of each source region. **(B)** RDM across cortical source orientations relative to the inner-skull surface normal (0° = radial; 90° = tangential), grouped into 15° bins. Lower RDM values indicate better agreement between the forward solutions (0 = identical topographies; 2 = opposite topographies). All comparisons used the whole-head sensor array with radial channels only. Corresponding results for NCS versus FEM are shown in the Appendix (Figure A7).

Signal amplitude differences (MAG%) were overall less clearly affected by source depth, both BEM and NCS producing larger median signal amplitudes than FEM for cortical sources (median MAG%: +5.14% and +5.35%, respectively), but smaller amplitudes for subcortical (−11.19% and =15.97%) and cerebellar sources (−11.99% and -5.37%). For the cortex, amplitudes of shallow sources were relatively aligned between forward solutions, while from a source depth of 10 mm the BEM and NCS forward solutions produced approximately 20% larger amplitudes than the reference FEM solution. For both BEM and NCS, quasi-radially oriented cortical sources tended to have smaller simulated signal amplitudes than FEM (0–15°; median MAG%: -15.9% and -13.7%, respectively), while more tangentially oriented sources tended to have larger amplitudes (75-90°; median MAG%: +21.0% and +20.5%, respectively). For both forward model comparisons, MAG% tended to increase with source depth in the cortex (Spearman *ρ* = .34 for FEM-BEM and .31 for FEM-NCS) and cerebellum (*ρ* = .38 and .39), but decrease with depth in the subcortex (*ρ* = -.24 and -.26) (Figure 11).

**Figure 11.**
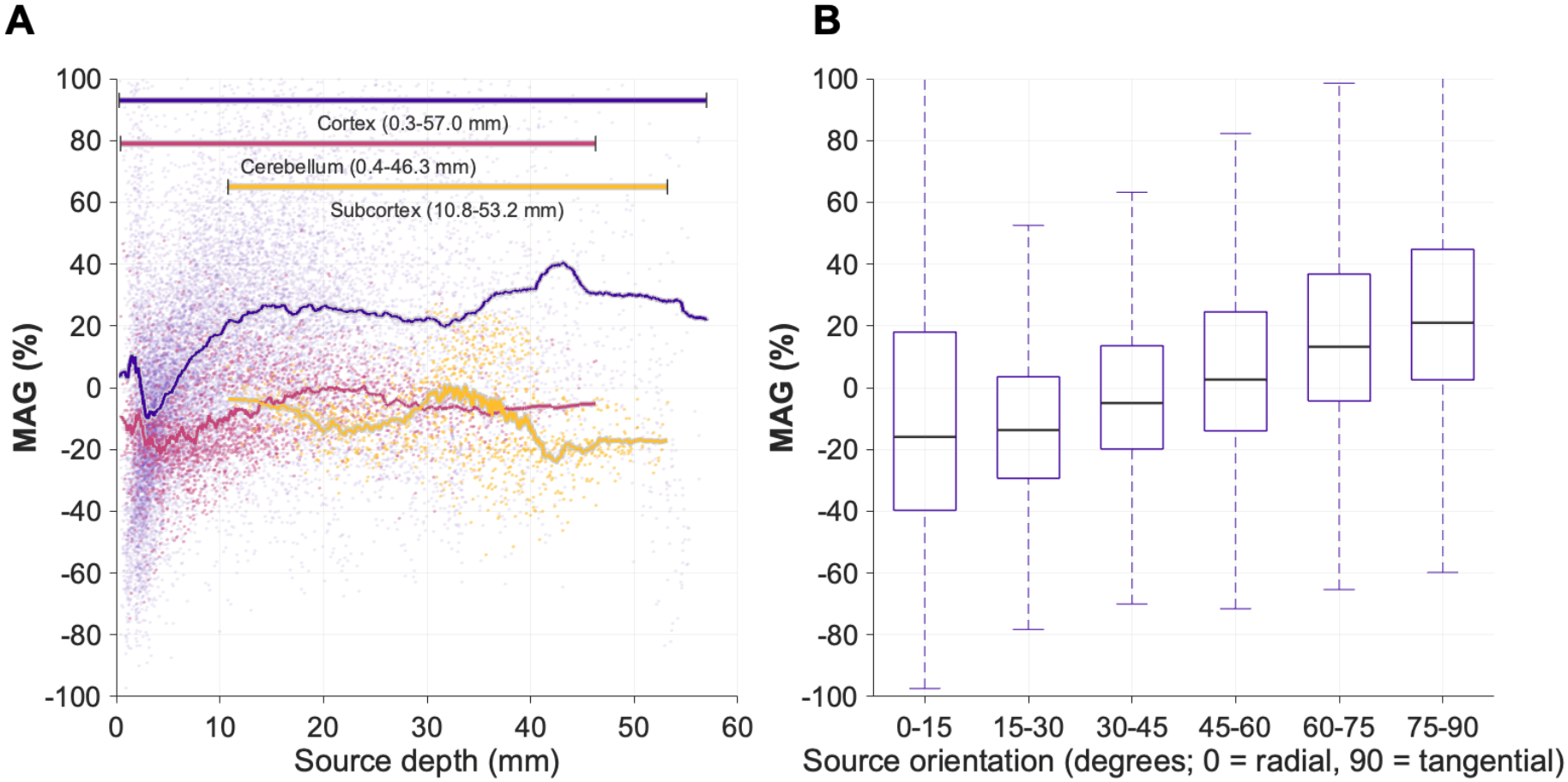
Effects of source depth and orientation on signal amplitude differences between BEM and FEM. Magnitude error (MAG%) between lead fields computed using the Boundary Element Method (BEM) and the Finite Element Method (FEM), with FEM serving as the reference. **(A)** MAG% as a function of source depth (minimum distance to the inner-skull surface) for cortical, subcortical and cerebellar sources. Points represent individual sources, solid lines indicate moving averages, and horizontal bars show the depth range of each source region. **(B)** MAG% across cortical source orientations relative to the inner-skull surface normal (0° = radial; 90° = tangential), grouped into 15° bins. MAG = 0% indicates identical signal magnitudes, while positive and negative values indicate larger and smaller magnitudes predicted by BEM relative to FEM, respectively. All comparisons used the whole-head sensor array with radial channels only. Corresponding results for NCS versus FEM are shown in the Appendix (Figure A8).

### 3.3. Triaxial OP-MEG sensors increase whole-brain source detectability

In the third part of the analysis, we assessed whether triaxial OP-MEG sensors increase source detectability relative to single-axis radial sensors. This analysis was conducted for the whole-head sensor array only, using the FEM reference forward solution.

Our results indicated that triaxial sensors increased the sensor array’s sensitivity to sources across the entire brain (Cortex: Median Signal Gain = 38.19%, MAD = 7.71%, signal gain for 100% of sources; Subcortex: Median Signal Gain = 54.85%, MAD = 3.15%, 100% of sources improved; Cerebellum: Median Signal Gain = 49.47%, MAD = 6.97%, 100% of sources improved).

Information capacity similarly increased across the entire brain (Table 2), with the largest relative gains for the cortex (33.47%), followed by the cerebellum (23.67%), and the subcortex (21.71%).

**Table 2.** Total information capacity for the whole-head sensor array with triaxial and radial-only configuration. Absolute capacities (bits/sample) depend on the number of modelled sources and are therefore not directly comparable between regions. For each comparison, mean source-power for the reference array (here, the radial-only sensor array) was scaled to 1. The same normalisation factor was applied to the test array (here, the triaxial sensor array) to preserve relative sensitivity differences. solutions, whereas the original locations were retained for the FEM. Although the average correction was small (0.57 mm) and affected only 8.3% of sources, source locations were not identical between forward solutions for these superficial sources. This may have contributed to the elevated topographical errors observed for sources close to the inner skull boundary.

| **Source region** | **Radial-only sensors (bits/sample)** | **Triaxial sensors (bits/sample)** | **Information gain (bits/sample)** | **Relative gain (%)** |
|---|---|---|---|---|
| Cortex | 224.88 | 300.14 | 75.26 | 33.47 |
| Subcortex | 28.24 | 34.37 | 6.13 | 21.71 |
| Cerebellum | 40.27 | 49.80 | 9.53 | 23.67 |

We also explored whether tangential channel measurements might be more sensitive to the choice of forward model. Our results indicated that discrepancies in signal topography (RDM) between the NCS/BEM and the reference FEM forward model were indeed consistently greater for tangential than radial channels (see Appendix Table A5). However, the magnitudes of these differences were mostly small (median ΔRDM NCS vs. FEM = 0.014–0.054; median ΔRDM BEM vs. FEM = 0.009–0.028). Signal magnitude errors (MAG%) for cortical sources were nearly identical for tangential and radial channels (median ΔMAG% ≤ 0.1), while subcortical and cerebellar sources exhibited slightly elevated signal amplitude errors for tangential channels (median ΔMAG% NCS vs. FEM = 1.18–3.22; median ΔMAG% BEM vs. FEM = 0.67–1.95) (see Appendix Table A6 for details). Overall, these differences were substantially smaller than the topographical and amplitude errors due to forward model choice.

## 4. Discussion

This simulation study examined how OP-MEG may extend source imaging beyond the limits of conventional MEG through sensor coverage beyond the scalp and anatomically detailed forward modelling. Extending the array to the face and neck increased SNR and total information capacity in all three modelled source spaces, with the most pronounced gains in orbitofrontal, medial temporal, insular and selected subcortical regions. The three-compartment BEM reproduced the topographies of the six-compartment FEM reference more faithfully than the NCS, yet both simplified models showed systematic, region-dependent amplitude errors, which were most pronounced for deep sources. Finally, triaxial sensors increased signal strength and information capacity throughout the brain. Optimising OP-MEG sensor arrays based on the brain regions of interest and considering the entire head for sensor placement may provide a useful alternative to standard sensor arrays constrained to the scalp.

### 4.1. Flexible sensor placement increases detectability of difficult-to-image sources

The benefit of the whole-head array was spatially specific rather than uniform. Over 90% of sources in the lateral and medial orbitofrontal, parahippocampal and entorhinal cortices showed improved SNR, and gains were also widespread in the rostral anterior cingulate, inferior temporal and insular cortices. These regions lie at the ventral and anterior surfaces of the brain, where conventional helmets often provide sparse coverage. Not surprisingly, parietal and occipital regions, already well covered by scalp sensors, gained almost nothing. This pattern is in line with our expectation that additional coverage of the face would improve sensitivity to orbitofrontal and inferior temporal sources, although face and neck sensors were not evaluated separately, and is consistent with previous reports that optimised OP-MEG layouts can yield meaningful increases in signal strength and source separability for specific brain regions (Barry et al., 2019; Hill et al., 2020; Tierney et al., 2021).

For the subcortex, improvements were more modest in magnitude but nonetheless consistent, with the largest benefit observed for the nucleus accumbens and the thalamus, particularly its ventral posterior subdivision. The hypothesis that neck sensors would improve sensitivity to cerebellar sources received only partial support: around one in six cerebellar sources showed improved SNR, with gains concentrated in the anterior and inferior vermis.

However, the limited improvements seen across other subcortical and hippocampal areas suggest that the field extrema for these sources were already adequately sampled with the scalp-only array.

Importantly, while the SNR metric chosen in the present study focuses on the field extrema for each source, the conventional SNR formulation (Goldenholz et al., 2009), which averages noise-normalised signal power across all sensors, would be expected to yield lower SNR values for sources whose field extrema are already captured by the scalp-only array, provided that the additional sensors sample below-average noise-normalised signal power.

Extended sensor arrays may nevertheless provide complimentary information, relevant for source localisation. This is reflected in the total information capacity, which measures the amount of independent information captured by the whole array. The latter increased by 11–18% across source spaces, with the largest relative gain for the subcortex. Thus, even where the peak signal of an individual source was not increased, the additional sensors contributed new, non-redundant spatial information, which is expected to improve the separability of sources and thereby the spatial resolution of source reconstruction (Iivanainen et al., 2017; Roos et al., 2026). Furthermore, SNR improvements were largely independent of source depth and orientation, indicating that the benefits of extended coverage arise primarily from anatomical location relative to the new sensor positions rather than from depth per se.

### 4.2. Deep-source imaging benefits from greater forward model complexity

The forward model comparison indicates that the choice of head model becomes increasingly important as the target moves away from the cortex. For cortical sources, both simplified models agreed closely with the FEM reference in terms of topography. For subcortical and cerebellar sources, however, the NCS showed substantially larger topographical errors than the BEM, and both models underestimated signal amplitudes by approximately 10%. In contrast, cortical amplitudes were, on average, overestimated.

These discrepancies likely reflect anatomical features included only in the FEM reference: the highly conductive CSF, which shapes volume currents around deep structures, grey and white matter conductivity differences, and a detailed representation of the face, eyes and neck, precisely where extended arrays place additional sensors. Within the cortex, the largest topographical errors occurred for quasi-radial and very superficial sources with substantial overlap between source populations, due to the tendency of shallower cortical sources to be more radially oriented (Appendix Figure A6). The practical implications of these discrepancies may, however, be limited, given the generally low sensitivity of MEG to quasi-radial sources (Vorwerk et al., 2025). The magnetic field generated by quasi-radial sources is weak and dominated by volume currents, so that small modelling differences translate into large relative errors (Ahlfors et al., 2010; Hämäläinen et al., 1993; Vorwerk et al., 2014). For superficial sources, numerical inaccuracies near the inner skull boundary, may further contribute to the observed differences (Ahlfors et al., 2010; Stenroos & Sarvas, 2012).

Taken together, these results suggest that the potential of extended OP-MEG arrays for imaging deep and ventral structures is likely to require combination with anatomically realistic head models. While a three-compartment BEM may be adequate for cortical sources, volumetric approaches such as the FEM appear preferable when deep sources are of interest, consistent with previous work on spinal and deep-source modelling (O’Neill et al., 2025; Piastra et al., 2021; Vorwerk et al., 2025).

### 4.3. Triaxial OP-MEG sensors increase signal strength across the entire brain

Triaxial sensors increased signal strength for every modelled source, with median gains of approximately 38% for cortical, 55% for subcortical and 49% for cerebellar sources, and increased information capacity by 22-33%. The larger signal gain for deep sources is consistent with the view that tangential field components carry a substantial proportion of the signal from deeper sources (Ahlfors et al., 2010; Piastra et al., 2021). The larger relative gain in information capacity for the cortex likely reflects the greater spatial complexity of cortical fields, for which the additional tangential components provide more independent information. Although tangential channels were somewhat more sensitive to the choice of forward model, as previously suggested (Iivanainen et al., 2017), these differences were small compared with the differences between forward models themselves. The benefits of triaxial measurement therefore do not appear to be offset by increased susceptibility to forward modelling errors.

### 4.4. Limitations

#### Several limitations should be considered. First, to ensure the numerical stability of the BEM, sources close to the inner skull boundary were shifted inward for the BEM and NCS

Second, the SNR and information capacity metrics were computed under the assumption of fixed, spatially white and uncorrelated sensor noise. In this setting, the benefit of triaxial sensors is reflected only in increased signal strength. However, studies using real recordings have shown that a major advantage of triaxial sensors lies in improved suppression of environmental interference and better characterisation of the field (Brookes et al., 2021; Nurminen et al., 2013; Rea et al., 2022), which our simulations do not capture. Metrics that quantify source separability, such as correlations between lead-field subspaces (Roos et al., 2026) and point-spread or cross-talk functions, may provide a more informative assessment of triaxial and extended arrays in future work.

Third, all analyses were based on a single template head, the New York Head, and restricted to the left hemisphere. Although this model has been shown to perform comparably to individualised head models (Y. Huang et al., 2016), individual anatomy, particularly of the face, sinuses and neck, varies considerably, and the magnitude of both array and forward model effects may differ between individuals. This may be especially relevant when imaging participants with atypical head anatomy (e.g. following surgery or trauma) or young children whose cranial bones are not yet fully unfused and remain separated by sutures and fontanels (Lew et al., 2013, 2021). Fourth, the conductivity of the eyes was approximated by that of the CSF, and conductivities were assumed to be isotropic. Finally, the simulations assumed idealised point sensors with perfectly known locations and orientations, without integration of the magnetic field across the vapour cell (Bezsudnova et al., 2022). In practice, co-registration errors, sensor calibration errors and the practical challenges of placing sensors on the face and neck, including participant comfort and movement-related artefacts, will need to be addressed before the theoretical benefits demonstrated here can be realised experimentally.

## Conclusion

Optically-pumped magnetoencephalography (OP-MEG) offers the opportunity to develop anatomically-informed sensor layouts that break free from the rigid, scalp-only arrangement, inherited from cryogenic MEG systems. This simulation study demonstrates that extending sensor coverage to the face and neck yields widespread sensitivity gains, particularly for sources along the ventral and anterior surfaces of the brain, where conventional helmets often provide little or no coverage. Triaxial sensor configurations further improve signal strength and capture additional independent information about source activity. At the same time, our results suggest that accurate imaging of deep and ventral structures benefits from anatomically realistic head models, such as the Finite Element Method (FEM), which allow for modelling of the highly conductive CSF, which shapes volume currents around deep structures. Experimental validation is now needed to establish how these predicted benefits translate into improved source reconstruction under realistic recording conditions.

## Declaration of the Use of AI

ChatGPT (OpenAI) was used during manuscript preparation to provide editorial feedback and suggest improvements to writing style, clarity and readability, including minor revisions to the text. It was also used to review and provide advice on MATLAB analysis code. All AI-assisted text and code were critically reviewed by the first author and revised where necessary. The authors take full responsibility for the content and scientific integrity of the manuscript.

## Data and Code Availability

The MATLAB code used to perform the simulations and analyses presented in this study is publicly available at https://github.com/sascha-woelk/opmeg-deep-source-imaging. The New York Head model (Huang et al., 2016) and the Melbourne Subcortex Atlas (Tian et al., 2020) are openly available at https://www.parralab.org/nyhead/ and https://github.com/yetianmed/subcortex, respectively.

## Author Contributions

Sascha P. Woelk: Conceptualization, Methodology, Formal analysis, Investigation, Data curation, Validation, Visualization, Writing – original draft, Writing – review & editing. Johannes Vorwerk: Methodology, Investigation, Data curation, Writing – review & editing. Sajjad Zabbah: Formal analysis, Writing – review & editing. Ken-Ichiro Tsutsui: Funding acquisition, Writing – review & editing. Keiichi Kitajo: Funding acquisition, Writing – review & editing. Gareth R. Barnes: Conceptualization, Methodology, Supervision, Project administration, Writing – review & editing. Sven Bestmann: Conceptualization, Methodology, Supervision, Project administration, Funding acquisition, Writing – original draft, Writing – review & editing.

## Ethics Statement

This study involved computational simulations using publicly available anatomical models and atlases. No new human participant data were collected.

## Appendix

**Table A1.**
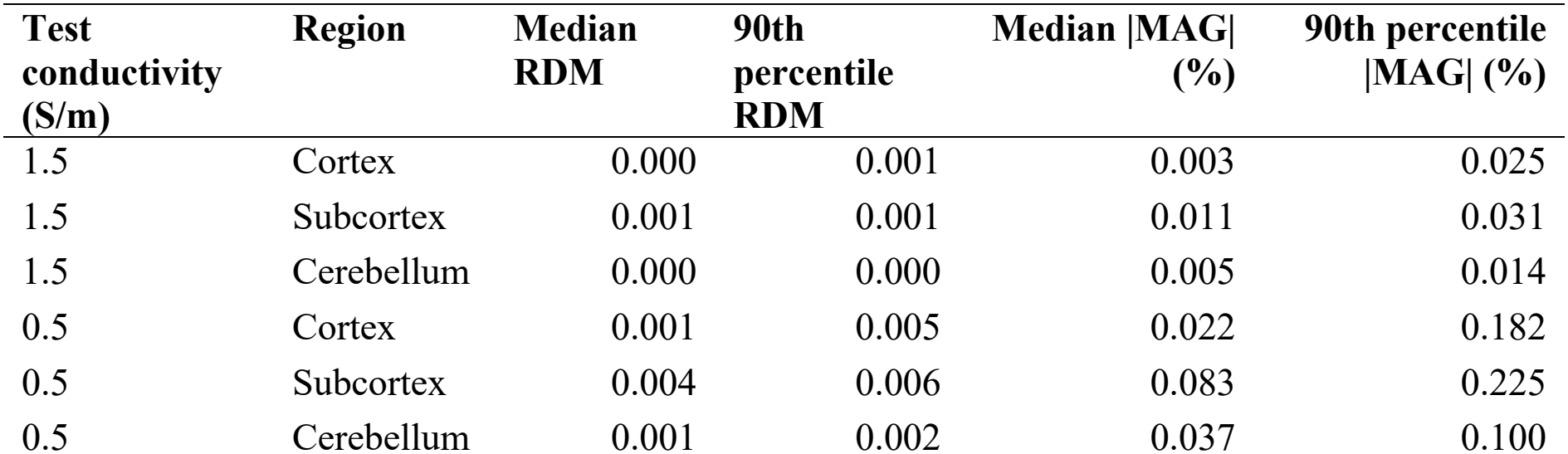
The influence of eyeball conductivity uncertainty on the FEM forward solution. Reference conductivity = 1.790 S/m. Tested conducvities are based on Opitz et al. (2015) and Callejón-Leblic and Miranda (2021).

| **Test conductivity (S/m)** | **Region** | **Median RDM** | **90th percentile RDM** | **Median \|MAG\| (%)** | **90th percentile \|MAG\| (%)** |
|---|---|---|---|---|---|
| 1.5 | Cortex | 0.000 | 0.001 | 0.003 | 0.025 |
| 1.5 | Subcortex | 0.001 | 0.001 | 0.011 | 0.031 |
| 1.5 | Cerebellum | 0.000 | 0.000 | 0.005 | 0.014 |
| 0.5 | Cortex | 0.001 | 0.005 | 0.022 | 0.182 |
| 0.5 | Subcortex | 0.004 | 0.006 | 0.083 | 0.225 |
| 0.5 | Cerebellum | 0.001 | 0.002 | 0.037 | 0.100 |

**Figure A1.**
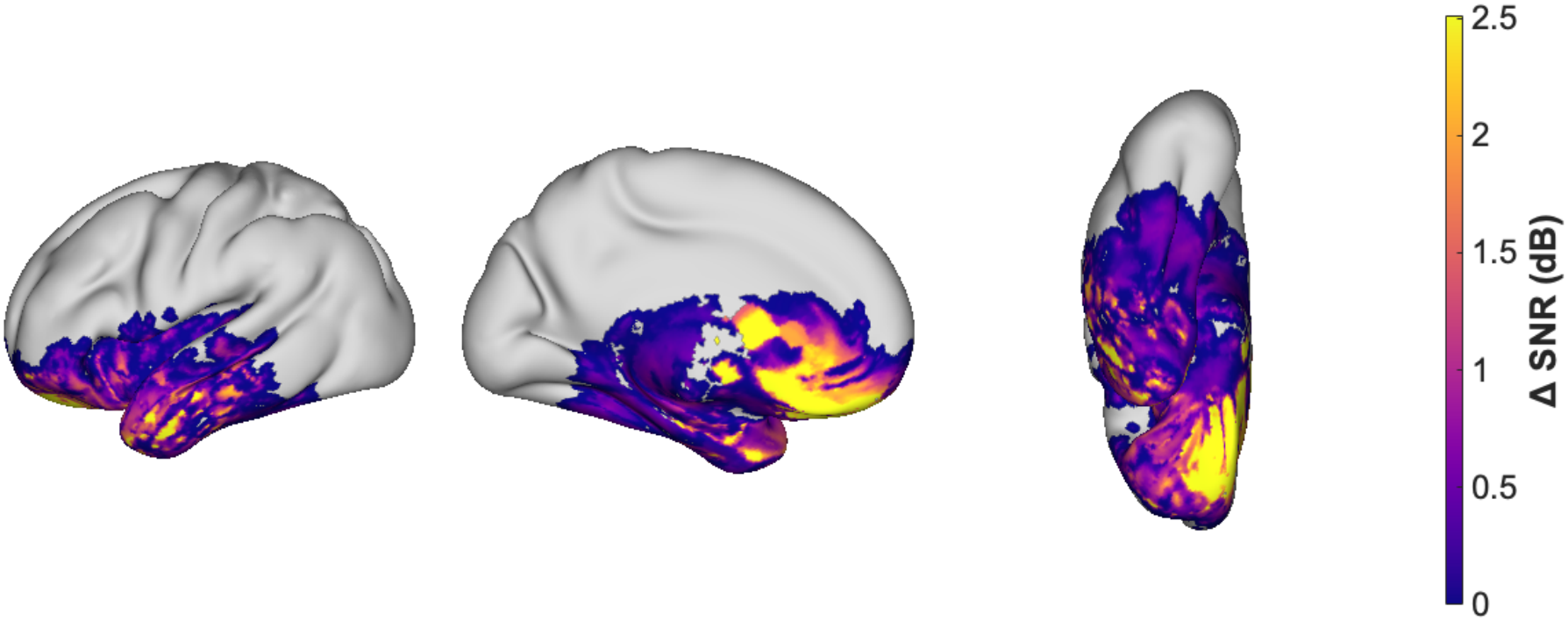
Spatial distribution of ΔSNR for cortical sources (triaxial sensors) ΔSNR between triaxial whole-head and triaxial scalp-only sensor arrays. Results are projected onto an inflated cortical surface to improve anatomical visibility. Views are shown from left to right: lateral, medial, and ventral. Only positive ΔSNR are highlighted. The colour scale is capped at the 90th percentile of positive ΔSNR, with higher values displayed at the maximum colour intensity.

**Figure A2.**
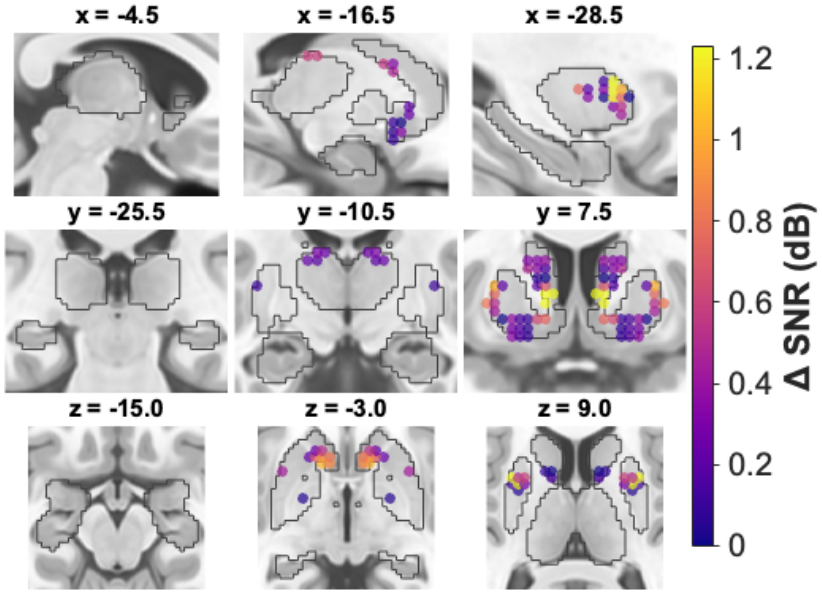
Spatial distribution of *Δ*SNR for subcortical sources (triaxial sensors) ΔSNR between triaxial whole-head and triaxial scalp-only sensor arrays. The three rows show sagittal, coronal, and axial sections, respectively. Slice coordinates are indicated in MNI space (mm). The ICBM152 structural MRI serves as the anatomical background, with subcortical region boundaries outlined in black. Only positive ΔSNR are highlighted. The colour scale for ΔSNR is capped at the 90th percentile of positive ΔSNR, with higher values displayed at the maximum colour intensity.

**Figure A3.**
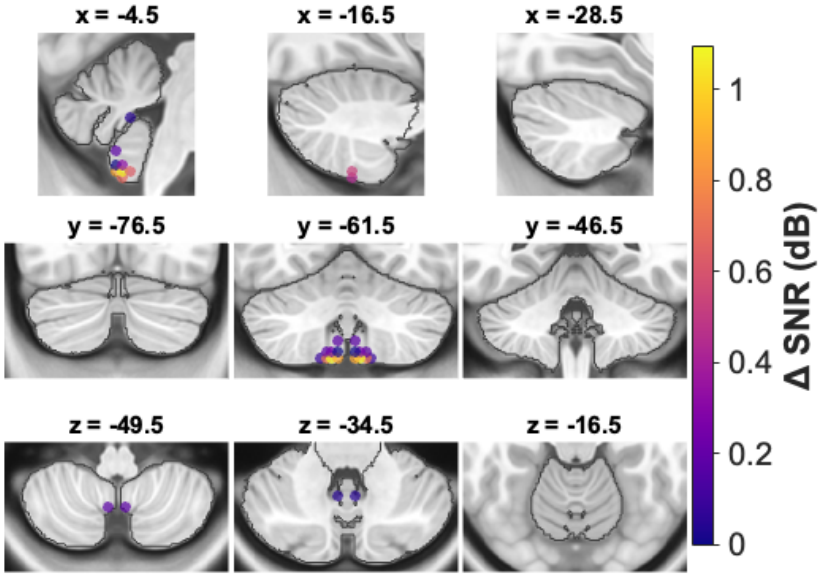
Spatial distribution of ΔSNR for cerebellar sources (triaxial sensors) ΔSNR between triaxial whole-head and triaxial scalp-only sensor arrays. The three rows show sagittal, coronal, and axial sections, respectively. Slice coordinates are indicated in MNI space (mm). The ICBM152 structural MRI serves as the anatomical background, with cerebellar region boundaries outlined in black. Only positive ΔSNR are highlighted. The colour scale is capped at the 90th percentile of positive ΔSNR, with higher values displayed at the maximum colour intensity.

**Figure A4.**
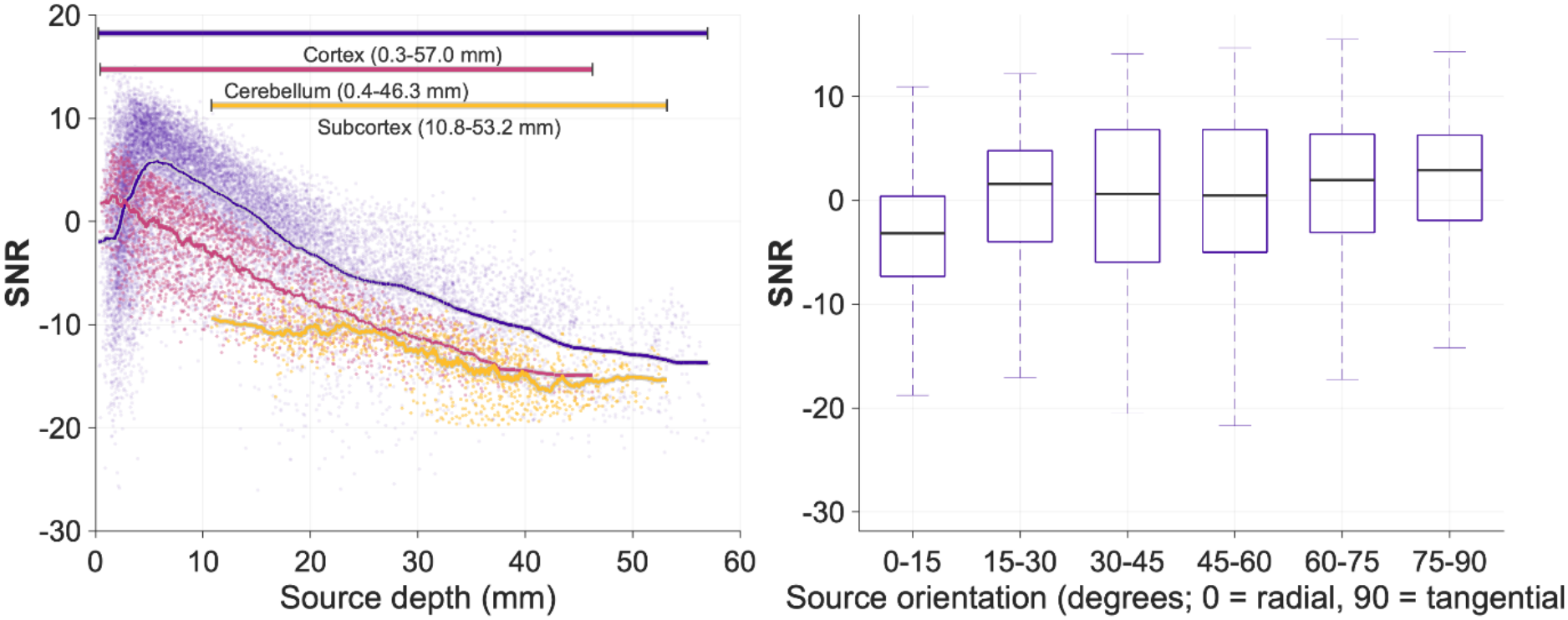
The influence of source depth and source orientation on SNR for the whole-head sensor array. **(A)** SNR as a function of source depth (minimum distance to the inner-skull surface) for cortical, subcortical and cerebellar sources. Points represent individual sources, solid lines indicate moving averages, and horizontal bars show the depth range of each source region. **(B)** SNR across cortical source orientations relative to the inner-skull surface normal (0° = radial; 90° = tangential), grouped into 15° bins. Estimates were obtained using the whole-head sensor array with radial channels only.

**Figure A5.**
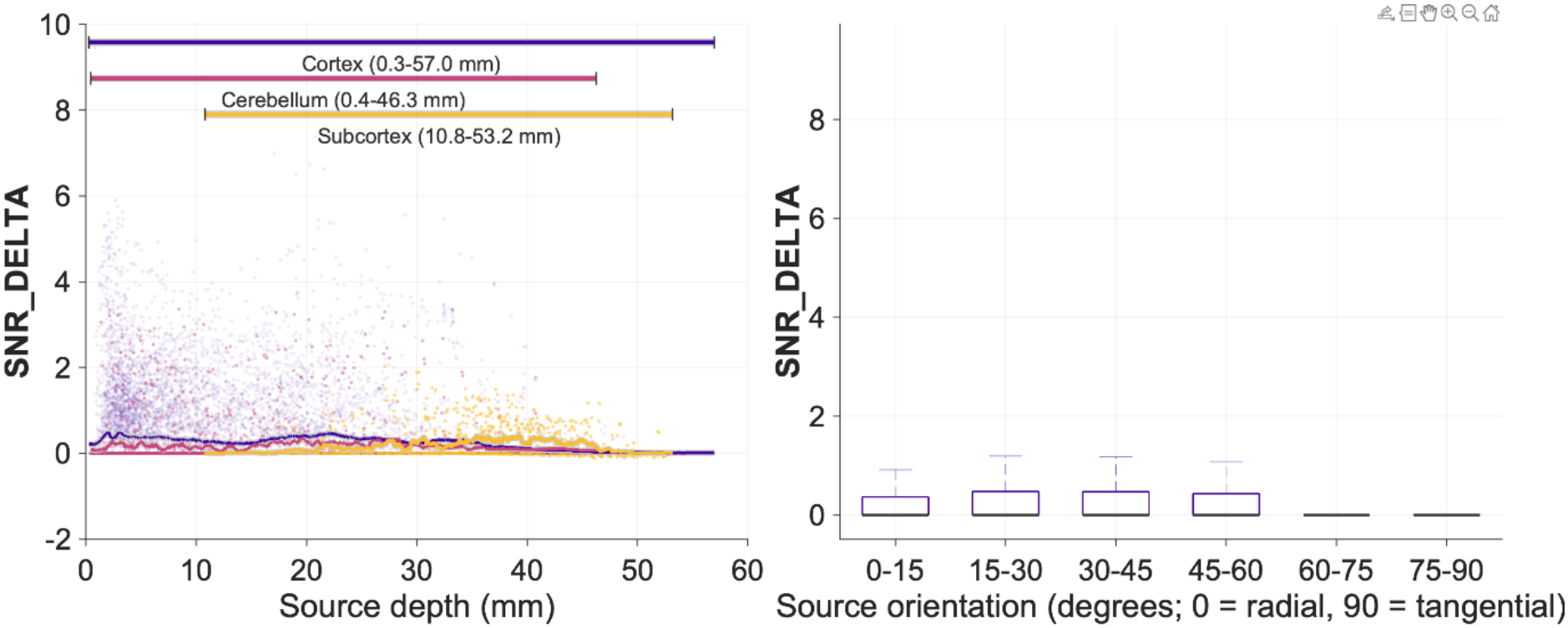
The influence of source depth and source orientation on SNR differences between the whole-head sensor array and the scalp-only sensor array. **(A) ΔSNR** as a function of source depth (minimum distance to the inner-skull surface) for cortical, subcortical and cerebellar sources. Points represent individual sources, solid lines indicate moving averages, and horizontal bars show the depth range of each source region. **(B) ΔSNR** across cortical source orientations relative to the inner-skull surface normal (0° = radial; 90° = tangential), grouped into 15° bins. Estimates were obtained using radial channels only.

**Table A2.** Cortical SNR improvement for the whole-head array relative to the scalp-only array. Median SNR improvements and their corresponding median absolute deviations (MADs) were calculated exclusively from source locations showing positive SNR differences. The 90th percentile (P90) was calculated across all source locations within each region, including those with zero or negative differences. P90 may there be lower than the median **Δ**SNR, when fewer than 20% of sources improve. Source locations were assigned to brain regions based on the CerebrA anatomical atlas (Manera et al., 2020), which shares the same anatomical reference brain (MNI152 nonlinear symmetric) as the New York Head model. Sources were assigned to anatomical atlas regions using direct voxel lookup with, as a fallback, nearest-neighbour assignment within 5 mm distance.

| **Region** | **Sources (n)** | **Sources improved (%)** | **Median ΔSNR (dB)** | **MAD ΔSNR (dB)** | **P90 ΔSNR (dB)** |
|---|---|---|---|---|---|
| **CORTEX** | **33549** | **25.60** | **1.09** | **0.55** | **1.34** |
| **Frontal Cortex** | **12054** | **26.61** | **1.10** | **0.60** | **1.46** |
| Lateral Orbitofrontal | 1187 | 96.38 | 1.23 | 0.69 | 3.60 |
| Medial Orbitofrontal | 814 | 90.79 | 1.99 | 0.69 | 2.98 |
| Pars Orbitalis | 279 | 79.57 | 0.97 | 0.41 | 1.60 |
| Pars Triangularis | 588 | 45.75 | 0.89 | 0.38 | 1.40 |
| Pars Opercularis | 552 | 10.87 | 0.55 | 0.32 | 0.15 |
| Rostral Middle Frontal | 1494 | 18.21 | 0.83 | 0.41 | 0.78 |
| Caudal Middle Frontal | 1018 | 0.00 |  |  | 0.00 |
| Superior Frontal | 3436 | 12.98 | 0.69 | 0.30 | 0.40 |
| Precentral | 1988 | 2.82 | 0.39 | 0.28 | 0.00 |
| Paracentral | 698 | 0.00 |  |  | 0.00 |
| **Temporal Cortex** | **6801** | **63.77** | **1.10** | **0.49** | **1.86** |
| Superior Temporal | 1964 | 61.20 | 0.98 | 0.39 | 1.67 |
| Middle Temporal | 1662 | 47.65 | 1.52 | 0.65 | 2.31 |
| Inferior temporal | 897 | 77.59 | 1.06 | 0.53 | 2.15 |
| Transverse Temporal | 215 | 31.16 | 0.70 | 0.31 | 0.89 |
| Entorhinal | 341 | 90.03 | 0.69 | 0.48 | 2.27 |
| Parahippocampal | 642 | 93.93 | 1.39 | 0.29 | 1.87 |
| Fusiform | 1080 | 62.04 | 0.96 | 0.41 | 1.52 |
| **Parietal Cortex** | **8287** | **0.10** | **0.19** | **0.13** | **0.00** |
| Postcentral | 2124 | 0.24 | 0.28 | 0.16 | 0.00 |
| Supramarginal | 1207 | 0.17 | 0.06 | 0.05 | 0.00 |
| Inferior Parietal | 1787 | 0.06 | 0.26 | 0.00 | 0.00 |
| Superior Parietal | 1843 | 0.00 |  |  | 0.00 |
| Precuneus | 1326 | 0.00 |  |  | 0.00 |
| **Occipital Cortex** | **3864** | **2.41** | **0.37** | **0.21** | **0.00** |
| Lingual | 974 | 9.55 | 0.37 | 0.21 | 0.00 |
| Cuneus | 753 | 0.00 |  |  | 0.00 |
| Lateral Occipital | 1651 | 0.00 |  |  | 0.00 |
| Pericalcarine | 486 | 0.00 |  |  | 0.00 |
| **Cingulate Cortex** | **1773** | **23.24** | **0.92** | **0.78** | **1.38** |
| Rostral Anterior Cingulate | 328 | 86.28 | 1.85 | 1.18 | 3.43 |
| Caudal Anterior Cingulate | 391 | 18.93 | 0.38 | 0.24 | 0.37 |
| Posterior Cingulate | 566 | 0.00 |  |  | 0.00 |
| Isthmus Cingulate | 488 | 11.27 | 0.22 | 0.16 | 0.03 |
| **Insular Cortex** | **770** | **68.96** | **1.17** | **0.59** | **2.40** |
| Insula | 770 | 68.96 | 1.17 | 0.59 | 2.40 |
| Unassigned | 1324 | 73.87 | 1.20 | 0.67 | 3.22 |

**Table A3.** Subcortical SNR improvement for the whole-head array relative to the scalp-only array. Median SNR improvements and their corresponding median absolute deviations (MADs) were calculated exclusively from source locations showing positive SNR differences. The 90th percentile (P90) was calculated across all source locations within each region, including those with zero or negative differences. P90 may there be lower than the median **Δ**SNR, when fewer than 20% of sources improve. Source locations were assigned to brain regions based on Scale II (32 bilateral regions, i.e. 16 per hemisphere) of the Melbourne Subcortex Atlas (Tian et al., 2020), which was also used for subcortical source space generation.

| **Region** | **Sources (n)** | **Sources improved (%)** | **Median ΔSNR (dB)** | **MAD ΔSNR (dB)** | **P90 ΔSNR (dB)** |
|---|---|---|---|---|---|
| **SUBCORTEX** | **1032** | **36.63** | **0.49** | **0.26** | **0.75** |
| **Thalamus** | **341** | **51.91** | **0.49** | **0.22** | **0.75** |
| THA-VP-lh | 49 | 95.92 | 0.71 | 0.16 | 1.05 |
| THA-VA-lh | 158 | 52.53 | 0.41 | 0.18 | 0.66 |
| THA-DA-lh | 83 | 40.96 | 0.49 | 0.22 | 0.63 |
| THA-DP-lh | 51 | 25.49 | 0.42 | 0.21 | 0.47 |
| **Nucleus Accumbens** | **40** | **70.00** | **0.63** | **0.24** | **0.95** |
| NAc-shell-lh | 18 | 83.33 | 0.62 | 0.23 | 0.90 |
| NAc-core-lh | 22 | 59.09 | 0.70 | 0.28 | 1.00 |
| **Putamen** | **265** | **40.38** | **0.54** | **0.36** | **1.00** |
| pPUT-lh | 135 | 53.33 | 0.81 | 0.38 | 1.22 |
| aPUT-lh | 130 | 26.92 | 0.30 | 0.18 | 0.39 |
| **Caudate** | **102** | **36.27** | **0.62** | **0.28** | **1.03** |
| pCAU-lh | 34 | 38.24 | 0.47 | 0.14 | 0.64 |
| aCAU-lh | 68 | 35.29 | 0.76 | 0.43 | 1.27 |
| **Globus Pallidus** | **22** | **13.64** | **0.08** | **0.04** | **0.06** |
| pGP-lh | 11 | 27.27 | 0.08 | 0.04 | 0.20 |
| aGP-lh | 11 | 0.00 |  |  | 0.00 |
| **Hippocampus** | **165** | **15.76** | **0.23** | **0.09** | **0.20** |
| pHIP-lh | 82 | 19.51 | 0.25 | 0.09 | 0.24 |
| aHIP-lh | 83 | 12.05 | 0.21 | 0.13 | 0.04 |
| **Amygdala** | **97** | **0.00** |  |  | **0.00** |
| lAMY-lh | 55 | 0.00 |  |  | 0.00 |
| mAMY-lh | 42 | 0.00 |  |  | 0.00 |

**Table A4.** Cerebellar SNR improvement for the whole-head array relative to the scalp-only array. Median SNR improvements and their corresponding median absolute deviations (MADs) were calculated exclusively from source locations showing positive SNR differences. The 90th percentile (P90) was calculated across all source locations within each region, including those with zero or negative differences. P90 may there be lower than the median **Δ**SNR, when fewer than 20% of sources improve. Source locations were assigned to brain regions based on the CerebrA anatomical atlas (Manera et al., 2020), which shares the same anatomical reference brain (MNI152 nonlinear symmetric) as the New York Head model.

| **Region** | **Sources (n)** | **Sources improved (%)** | **Median ΔSNR (dB)** | **MAD ΔSNR (dB)** | **P90 ΔSNR (dB)** |
|---|---|---|---|---|---|
| **CEREBELLUM** | **2252** | **15.63** | **0.87** | **0.62** | **0.52** |
| **Hemispheric Cerebellum** | **2027** | **14.75** | **0.82** | **0.58** | **0.41** |
| Cerebellum Gray Matter | 2027 | 14.75 | 0.82 | 0.58 | 0.41 |
| **Vermis** | **225** | **23.56** | **1.08** | **0.60** | **1.32** |
| Vermal lobules I-V | 108 | 31.48 | 1.13 | 0.76 | 2.03 |
| Vermal lobules VI-VII | 60 | 0.00 |  |  | 0.00 |
| Vermal lobules VIII-X | 57 | 33.33 | 1.08 | 0.47 | 1.54 |

**Table A5.** Differences in lead field topography between forward models for radial and tangential channels. Values represent relative difference measures (RDM) between forward models. ΔRDM (T − R) represents the median difference in RDM between tangential and radial channels. T > R (%) indicates the percentage of sources exhibiting greater RDM for tangential than radial channels. Larger values indicate greater discrepancies in lead field topography.

| **Forward models** | **Source region** | **Radial RDM** | **Tangential RDM** | **ΔRDM (T − R)** | **T > R (%)** |
|---|---|---|---|---|---|
| BEM vs. FEM | Cortex | 0.214 | 0.226 | 0.009 | 73.6 |
|  | Subcortex | 0.323 | 0.355 | 0.028 | 95.3 |
|  | Cerebellum | 0.321 | 0.329 | 0.009 | 87.4 |
| NCS vs. FEM | Cortex | 0.271 | 0.288 | 0.014 | 76.2 |
|  | Subcortex | 0.513 | 0.572 | 0.054 | 99.2 |
|  | Cerebellum | 0.429 | 0.456 | 0.025 | 97.1 |

**Table A6.**
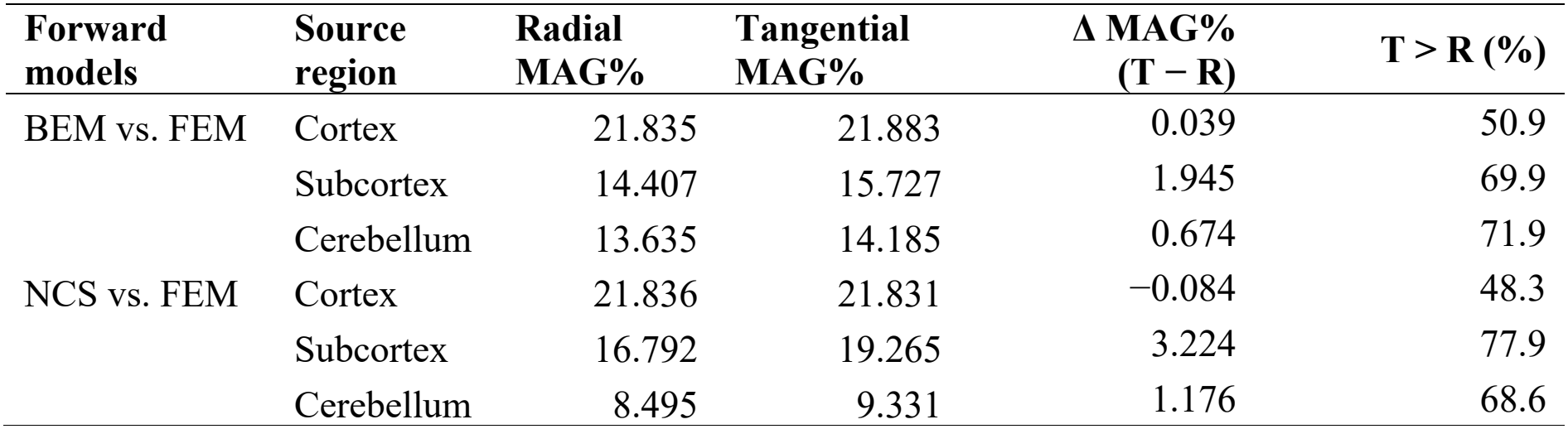
Differences in lead field magnitude between forward models for radial and tangential channels. Values represent median absolute magnitude differences (MAG%) between forward models. ΔMAG% (T − R) represents the median difference in absolute MAG between tangential and radial channels. T > R (%) indicates the percentage of sources exhibiting greater absolute MAG% for tangential than radial channels. Larger values indicate greater discrepancies in signal magnitude.

**Figure A6.**
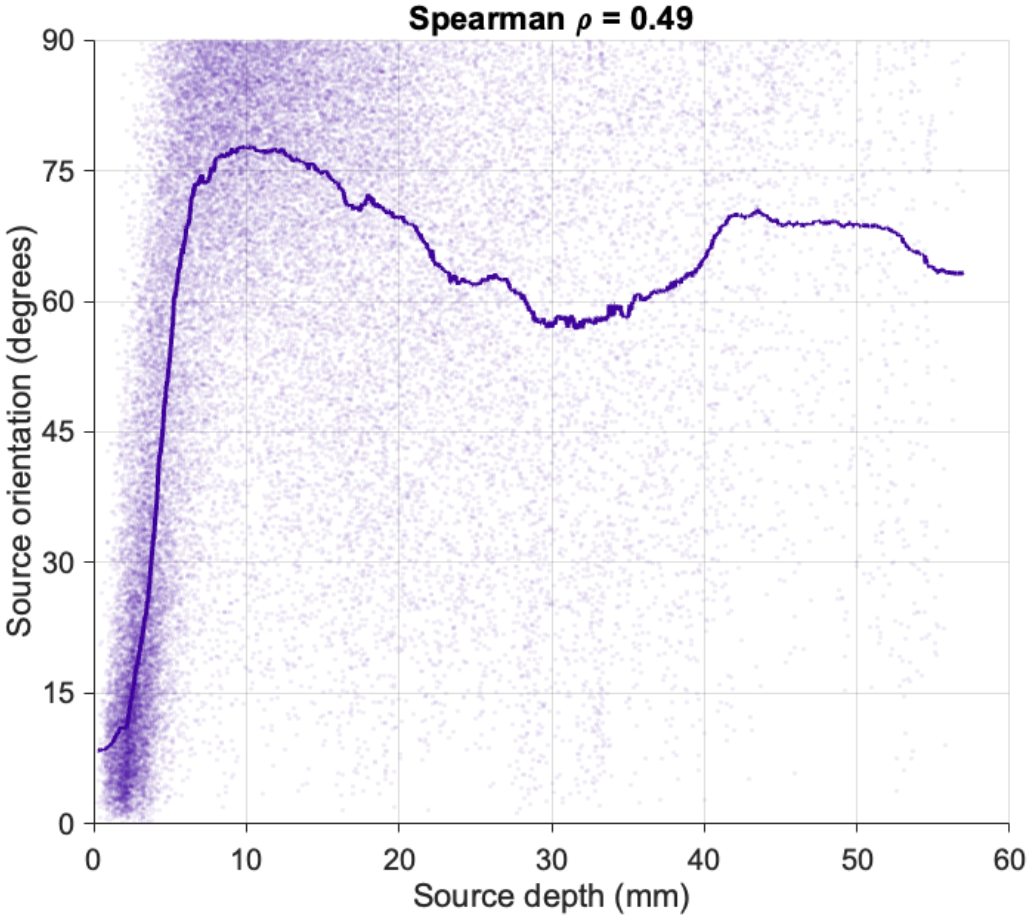
Relationship between cortical source depth and orientation. Scatter plot showing cortical source orientation relative to the local inner-skull surface normal (0° = radial, 90° = tangential) as a function of source depth, defined as the minimum Euclidean distance to the inner-skull surface. Point represents individual sources, the solid line indicates the moving median.

**Figure A7.**
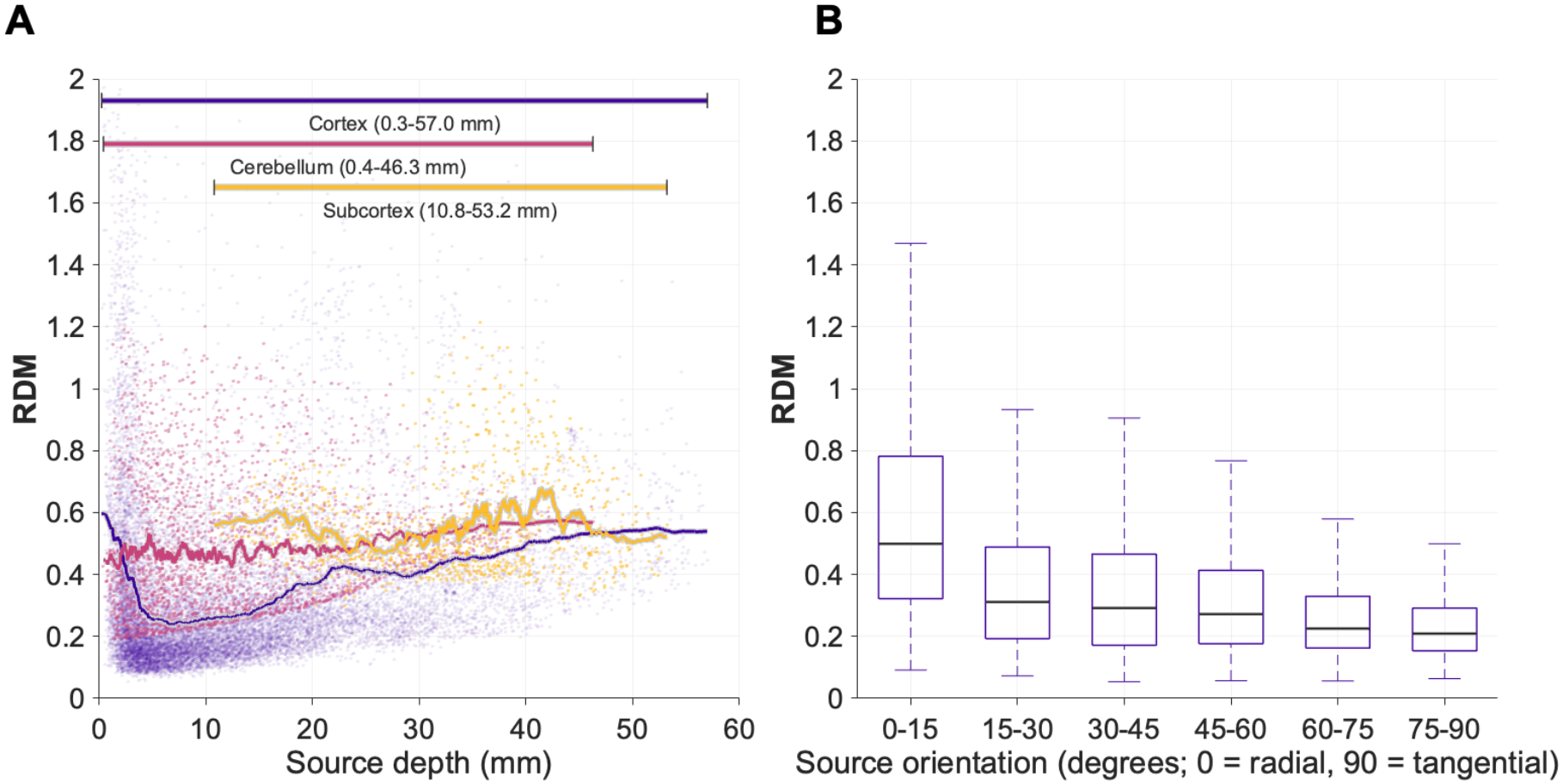
Signal topography differences (RDM) between NCS and FEM as a function of source depth and orientation. **(A)** RDM as a function of source depth (minimum distance to the inner-skull surface) for cortical, subcortical and cerebellar sources. Points represent individual sources, solid lines indicate moving averages, and horizontal bars show the depth range of each source region. **(B)** RDM across cortical source orientations relative to the inner-skull surface normal (0° = radial; 90° = tangential), grouped into 15° bins. Lower RDM values indicate better agreement between the forward solutions (0 = identical topographies; 2 = opposite topographies). All comparisons used the whole-head sensor array with radial channels only.

**Figure A8.**
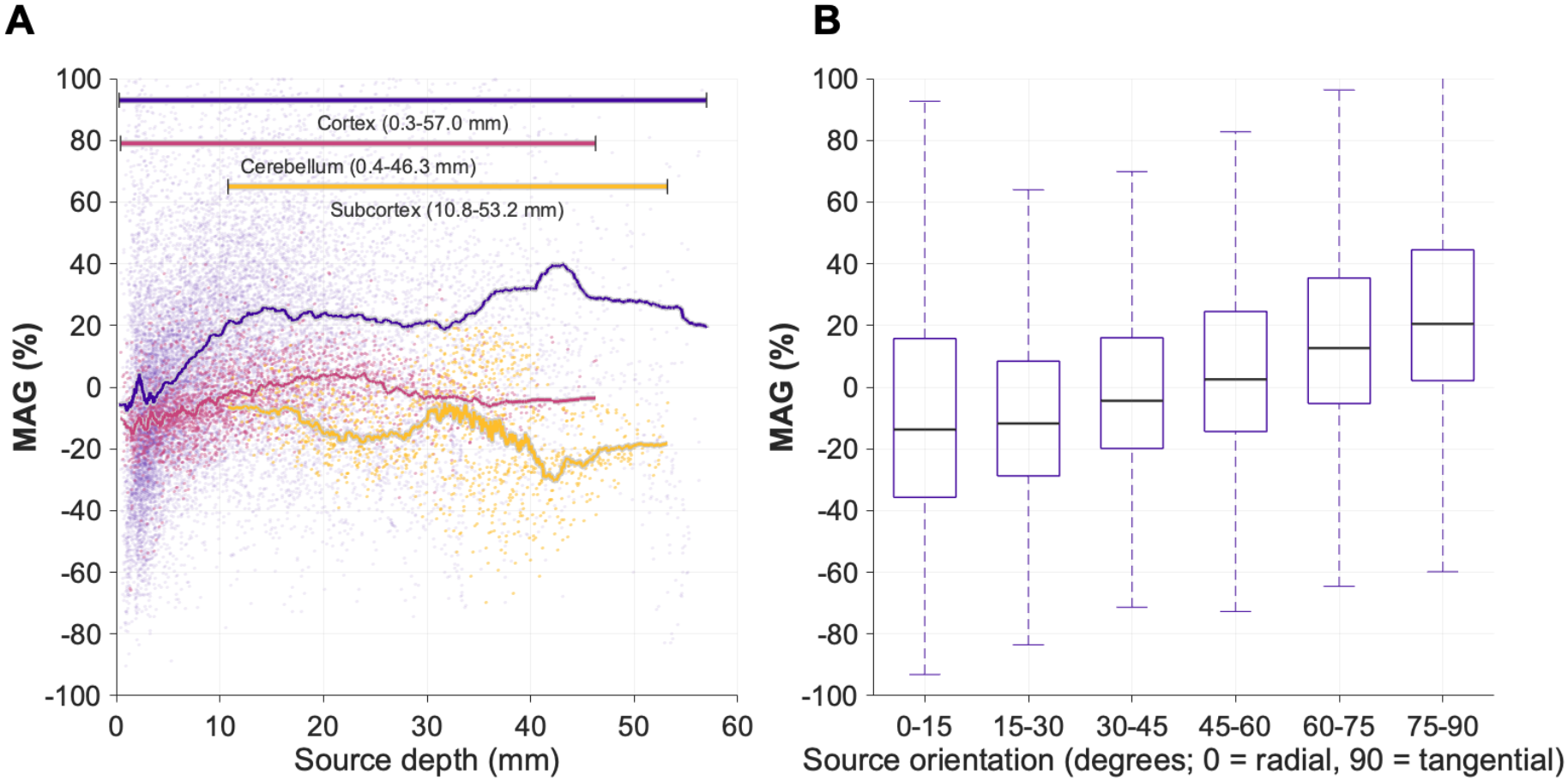
Signal amplitude differences (MAG%) between NCS and FEM as a function of source depth and orientation. **(A)** MAG% as a function of source depth (minimum distance to the inner-skull surface) for cortical, subcortical and cerebellar sources. Points represent individual sources, solid lines indicate moving averages, and horizontal bars show the depth range of each source region. **(B)** MAG% across cortical source orientations relative to the inner-skull surface normal (0° = radial; 90° = tangential), grouped into 15° bins. MAG = 0% indicates identical signal magnitudes, while positive and negative values indicate larger and smaller magnitudes predicted by NCS relative to FEM, respectively. All comparisons used the whole-head sensor array with radial channels only.

